# Modelling the push and pull of bidirectional cell–matrix mechanics in confined cell migration

**DOI:** 10.64898/2026.11.29.770023

**Authors:** Saber Shakibi, Erika Tsingos

## Abstract

The mechanobiology of cell migration through confining extracellular matrix (ECM) encompasses multiple modalities, from pulling-dominated migration using focal adhesions to grab ECM fibers, to pushing-dominated modes harnessing hydrostatic pressure to displace ECM. Understanding how these migratory modes emerge and shift in highly diverse ECM environments is an open question that is difficult to address with experiments alone. Modelling can dissect the mechanistic contributions of individual processes to cell migration. However, computational models can only deliver mechanistic insight if their cell–ECM coupling is biophysically realistic. Here, we developed the surface force model, which explicitly represents bidirectional pushing and pulling forces between cells and ECM. We used this model as the coupling interface between a cellular Potts model which captures dynamic cell shape changes and a bead-spring model that simulates ECM mechanics. We challenged our setup by simulating pushing-dominated and pulling-dominated cell migration in two confining environments, a compliant microchannel and a complex ECM network. Across environments, the pushing-dominated modality gave rise to faster cell migration. In pulling-dominated migration, oscillatory cell motion emerged in microchannels, while in ECM networks cells self-confined through local ECM remodelling. In multicellular simulations, pushing cells opened up paths that facilitated migration of other cells, revealing a mechanism of collective cell migration. By explicitly representing cellular forces in confining environments, our model paves the way for mechanistic dissection of the mechanobiology of cell–ECM interactions.

## 1 Introduction

Cell migration is a fundamental biological process essential for numerous physiological functions including animal development, immune cell patrolling, and wound healing. It is also exploited by cancer cells to spread throughout the body. An ample literature has shown that cells employ multiple biophysical strategies to migrate^1–5^. One such strategy involves cells attaching to their surrounding extracellular matrix (ECM) via focal adhesion complexes. Contractile forces in the cytoskeleton connected to these adhesions result in traction forces on the ECM, allowing cells to translocate^1,2^. This pulling-dominated type of migration is typical for cells moving on top of flat substrates^1,3^ and generally in strongly contractile cells such as fibroblasts^6^. A different strategy involves using hydrostatic pressure or local actin polymerization to displace surrounding ECM thereby opening a path for migration^1–3,7^. This pushing-dominated mode is used by weakly contractile cells such as immune cells in focal adhesion-independent migration^7,8^.

The ECM affects cell migration both by influencing biochemical signalling and through bidirectional biophysical interactions with cells^2^. Theoretical modelling approaches have been instrumental in unravelling the complex interactions between cells and the ECM that shape cell migration. Over the years, a diverse range of models has been developed to capture different aspects of cell–ECM interactions (reviewed in^9,10^). One of the reasons behind the diversity of modelling approaches is the level of detail they use to conceptualize a cell. Similarly, the ECM can be also modelled using different approaches each suitable for a specific spatial scale. Combining different approaches in a so-called hybrid model enables to capture different scales and granularity, an instrumental and promising avenue to tackle the multiscale nature of cell–ECM mechanobiology^10,11^.

One such example is a hybrid model that combined a cellular Potts model (CPM) with a bead-spring model of the ECM^12^. The CPM is a versatile lattice-based formalism to simulate cells^13^. Since its introduction^14^, this model has been extended and applied to diverse contexts including immune cell migration^15^, tissue development^13^, and cancer cell migration in ECM^16^. One of the strengths of CPMs is their ability to represent dynamic cell shape changes, which are instrumental in migration of cells through the confining spaces in ECM networks^17^. In terms of ECM models, a bead-spring chain approach allows to relate microscopic single-chain properties and network topology to emerging bulk mechanical properties^18^. This approach is particularly useful for modeling interstitial ECM surrounding a cell, because the most common type of interstitial ECM in animal tissues is rich in collagen. Collagen networks have fiber length and pore sizes comparable with the cell size^19,20^. In other words, cells experience their surroundings as a fibrous environment with cell-sized cavities. Thus, a bead-spring representation of collagen ECM allows for a realistic consideration of the surroundings that a cell experiences, in contrast to a continuous representation that can only capture local averages^10^. As a result, combining the CPM and a fiber network representation of the ECM into a hybrid CPM–bead-spring model leverages the strong points of both models^11,12^. The CPM-bead-spring model was recently extended to include mechanosensitive focal adhesion dynamics, allowing to capture pulling-dominated migration of cells on a flat substrate^21^ and was applied to the morphogenesis of embryonic blood vessels^22^.

A crucial limitation of these prior approaches, however, is the lack of steric interactions to prevent cells and ECM from spatially overlapping, which is physically unrealistic. In addition, this limited the applicability of these models to simulating highly contractile cells crawling on top of a flat ECM substrate, prohibiting their application to pushing-dominated forms of cell migration, or to tissue contexts where cells are confined by ECM.

Here, we address this limitation by developing a new biophysical model to interface the CPM with the ECM bead-spring model, which we term ‘surface force model’. We implement the surface force model by introducing a set of particles coincident with the CPM’s cell boundary, and use it to simulate both pulling and pushing forces between cells and ECM. By coupling a model of intracellular dynamics to the surface force model, simulated cells dynamically switch between localized pulling and pushing forces. We show that this simple regulatory loop gives rise to emergent oscillatory motion in confining microchannels and local remodelling in ECM networks. In contrast, cells that retain pushing-dominated migration rapidly traverse confining microchannels and push apart ECM to create migration paths in complex networks. These cell-generated paths facilitate exploratory behavior of non-pushing cells, reminiscent of leader-follower dynamics in collective cell migration. Our versatile approach paves the way to systematic exploration of mechanistic hypotheses for the regulation of cell migration in confining environments.

## 2 Methods

### 2.1 CPM–bead-spring model

We adapted a previous hybrid CPM–bead-spring model^12^, and developed a new cell–ECM coupling that accounts for local biophysical forces acting at the cell surface, which we term ‘surface force model’. In the following, we briefly delineate the relevant features of the CPM–bead-spring model, referring the reader to the original publication for more details^12^. Cells are modeled using a CPM. In the CPM, the domain is discretized into a lattice, and each lattice site is identified by an integer value *σ*. A biological cell is identified by a set of lattice sites with equal *σ >* 0. In addition, lattice sites representing an impassable border and medium are identified by *σ* = −1 and *σ* = 0, respectively. The fundamental operation in the CPM is a *copy attempt*. In each copy attempt, a lattice site, **u** (also known as *source site*), tries to copy its *σ* value to site **v** (also known as *target site*) within its neighborhood, which we define here as Moore-8 neighborhood. A copy attempt is accepted with a probability that depends on the energy of the configurational change Δ*H* given by

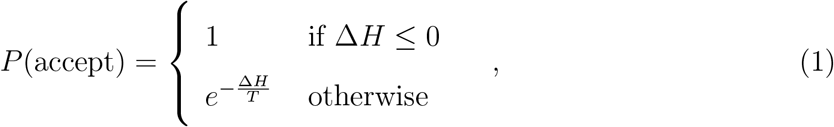

where *T* is a parameter that scales the stochasticity of the system and is often interpreted as the extent of active cell membrane ruffling^13,23^. The mathematical form for Δ*H* is chosen to represent biophysical factors that affect cell shape changes. We adopted standard terms to model the biophysics of cell-cell adhesion^14^, cell pressure, and cell surface tension^24^

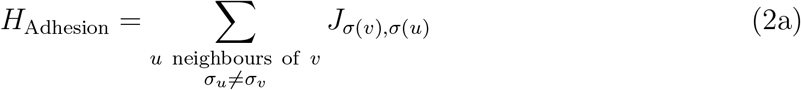

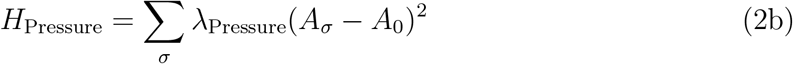

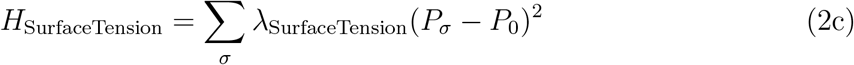

where *J* is a matrix of interfacial contact energies, *A_σ_* is the area of cell *σ*, *P_σ_* the perimeter of cell *σ*, and the other symbols are model parameters (see Table 1). We refer to a model driven only by these terms as the baseline CPM

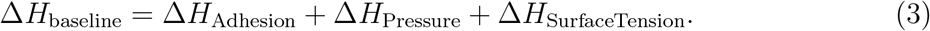

**Table 1:** Default parameter values used in simulations unless stated otherwise.

| **Symbol** | **Value** | **Explanation** |
|---|---|---|
| *T* | 100 | Scales frequency of cell membrane fluctuations. |
| *λ*<sub>Pressure</sub> | 0.1*T* | Lagrangian of cell pressure and area conservation term. |
| *A*<sub>0</sub> | 150 *µ*m<sup>2</sup> | Homeostatic cell area, proxy for cell volume conservation. Based on immune cells<sup>40,41</sup>. |
| *λ*<sub>SurfaceTension</sub> | 0.01*T* | Lagrangian of surface tension and perimeter conservation term. |
| *P*<sub>0</sub> | 300 | Homeostatic cell perimeter, proxy for homeostatic cell cortex size. |
| *J*<sub>Cell−Cell</sub> | 0 | Adhesion energy per unit interface between cells. |
| *J*<sub>Cell−Medium</sub> | 0 | Adhesion energy per unit interface between cells and medium. |
| *λ*<sub>ActMigration</sub> | 2.5*T* | Lagrangian of Act migration model term. Fitted to experimental data<sup>34</sup>. |
| MAX<sub>Act</sub> | 36 | Saturation level of Act migration model activity. Fitted to experimental data<sup>34</sup>. |
| *λ*<sub>Chemotaxis</sub> | 200*T* | Lagrangian of chemotaxis term. |
| *H*<sub>Connectivity</sub> | 500*T* | Penalty to discourage cell fragmentation. |
| *λ*<sub>SF</sub> | 0.1*T* | Lagrangian of surface force model coupling term. |
| *ε*<sub>*R*</sub> | 40 aJ | Amplitude of repulsive interaction potential. |
| *ε*<sub>*A*</sub> | 400 aJ | Amplitude of attractive interaction potential. |
| *ε*<sub>*f*</sub> | 0.0975 aJ | Amplitude of repulsive fiber-fiber interaction potential. |
| *ξ*<sub>*R*</sub> | 0.5*µm* | Length scale of repulsive interaction potential. |
| *ξ*<sub>*A*</sub> | 0.125*µm* | Length scale of attractive interaction potential. |
| *ξ*<sub>*f*</sub> | 0.5*µm* | Length scale of repulsive fiber-fiber interaction potential. |
| *r*<sub>cut,R</sub> | 1.0*µm* | Cut-off value of repulsive interaction potential. |
| *r*<sub>cut,A</sub> | 1.5*µm* | Cut-off value of attractive interaction potential. |
| *r*<sub>cut,f</sub> | 1.0*µm* | Cut-off value of repulsive fiber-fiber interaction potential. |
| Δ*t* | 0.001 s | Integration timestep of the ECM model. |
| *k*<sub>*s*</sub> | 4.33 × 10<sup>−3</sup> N/m | Stiffness of a single ECM fiber bond in triangular network. |
| *k*<sub>*f*</sub> | 3.1 × 10<sup>−2</sup> N/m | Stiffness of a single ECM fiber bond in random network<sup>12</sup>. |
| *f*<sub>0</sub> | 1.5625 *µm* | Rest length of intra-fiber bonds in random network<sup>12</sup>. |
| *k*<sub>*b*</sub> | 3.88 × 10<sup>−15</sup> N/rad<sup>−2</sup> | Bending modulus of a ECM fibers in random network<sup>12,21</sup>. |
| *θ*<sub>0</sub> | *π* rad | Preferential bending angle of fibers in random network<sup>12</sup>. |
| *γ* | 3.79 × 10<sup>−2</sup> Ns/m | Drag coefficient. |

In some simulations, we included additional terms to model cell migration powered by active forces such as cytoskeletal dynamics. To drive directed cell motion, we introduced a term for chemotactic sensing^25^, and incorporated a minimal model of self-polarizing cell migration, the Act model^26^. The Act model simulates an activity field throughout the interior of the cell that is a proxy of actin polymerization activity. These additional terms are defined as

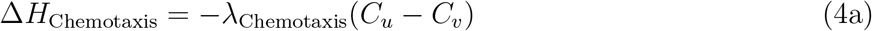

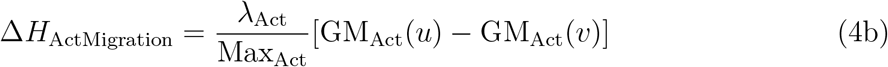

where *C_u_* and *C_v_* are the concentration of chemoattractant in lattice sites *u* and *v*, respectively, GM is the local geometric mean of the value of the Act activity field, and the remaining symbols are model parameters (see Table 1). For brevity, we summarize the energy contributions of all these models as Δ*H*_CPM_

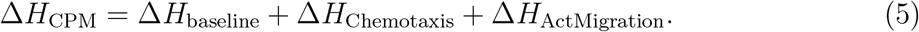

To prevent cell fragmentation, we used an algorithm that applies a penalty *H*_connectivity_ to copy attempts that would break local connectivity^27^.

The ECM network was represented with a bead–spring model. In this model, ECM fibers are discretized with beads that are linked by linear springs with spring constant *k_f_* and rest length *f*_0_, and angular springs with bending constant *k_b_* and resting angle *θ*_0_. Linear springs were also added between beads of different fibers to create a crosslinked network. The model was simulated using coarse-grained Brownian dynamics in an overdamped environment with viscosity *γ*.

The CPM and ECM models were solved alternately, such that each model exchanged information with the other at every simulation step, ensuring bidirectional interactions. One simulation step of the CPM model is called a Monte Carlo step (MCS) and consists of a number of copy attempts proportional to the size of the lattice.

In previous work, the coupling between cell and ECM models was realized by incorporating additional energy terms for Δ*H* that depended on tagged beads of the ECM^12^, or on creation of new bead and spring links connecting the CPM to the ECM^21,22^. Here, we instead develop the surface force model as a novel coupling method, explained in the following subsection.

The CPM implementation for modelling cells used the software package Tissue Simulation Toolkit^27^, the ECM model was solved with the molecular dynamics package HOOMD-blue^28^, and the software components were bridged using MUSCLE3^29^.

### 2.2 Surface force model

The surface force model represents bidirectional mechanical interactions between CPM and ECM and aims to simulate forces acting at the membrane, such as pulling traction forces from integrin adhesions^5^ or filopodia^30,31^, and pushing forces from cell blebbing or steric volume exclusion effects^2,7,32^. The coupling to the CPM is given by the term Δ*H*_SF_ introduced in the energy function

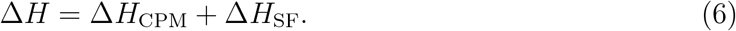

We defined Δ*H*_SF_ as

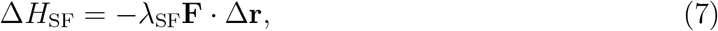

where *λ*_SF_ scales the strength of this interaction, **F** is the net force on a cell membrane site from interactions with ECM fibers, and Δ**r** = **v** − **u** is the displacement vector from site **u** to **v**. The negative sign ensures that when the direction of the copy attempt Δ**r** aligns with the force vector **F** the system energy is reduced, increasing the probability of accepting the move. The force field, **F**, was calculated by the molecular dynamics simulation of the ECM model evaluated at membrane beads placed in locations corresponding to the cell boundary of the discretized CPM. The locations of these membrane beads depended solely on the CPM cell shape. Thus, when the dynamics of the ECM were solved, they were treated as mechanically fixed. Although the position of membrane beads was not updated, they affected the positioning of the ECM beads via interaction potentials, and influenced the CPM via the force field **F** acting on these membrane beads which is used in Eq. 7. Thus, membrane beads enable bidirectional mechanical coupling between cell and ECM.

For the interaction between membrane beads and ECM fiber beads, we selected a shifted Mie potential of the form

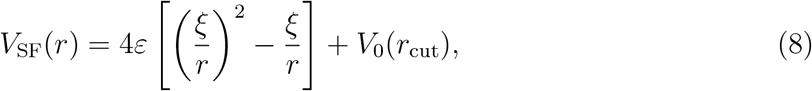

where *ε* controls the strength of this interaction, *ξ* controls the typical interaction distance and *V*_0_(*r*_cut_) denotes a shift to ensure the potential is zero at a cut-off distance *r*_cut_. Different values of *ε*, *ξ*, and *r*_cut_ were used to model repulsive or attractive forces between membrane beads and ECM fibers, denoted respectively by subscripts *_R_* and *_A_*. Similarly, we also introduced repulsive interaction potentials between ECM beads to prevent their overlap, and we denote the corresponding parameters by subscript *_f_*. The exponents 2 and 1 in the Mie potential were chosen to obtain a smooth potential avoiding numerical instabilities.

Although the term in Eq. 7 makes it less favorable for the CPM to pursue copy attempts that would lead to overlap with the ECM, due to the stochastic nature of the model such unphysical interactions could still occur at low probability. To entirely prevent such situations, the location of fiber beads in the proximity of membrane beads was reported to the CPM. Lattice sites corresponding to a rasterization of inter-bead bonds were then assigned as impassable border sites (*σ* = −1). An update scheme ensured that upon ECM fiber movement previously impassable sites were changed back into medium sites (*σ* = 0).

### 2.3 Construction of deformable ECM channel

We constructed a deformable ECM channel mimicking properties of elastic gels with small pore sizes that cells cannot penetrate (e.g. agarose or polyacrylamide gels). ECM beads were arranged into two regular triangular mesh networks separated by a given channel width. The networks were periodic in the horizontal direction, and at the top and bottom of the simulation domain three rows of beads were mechanically fixed. Beads were linked by harmonic linear springs with stiffness *k_s_*.

A single cell, seeded as a single lattice site, was inserted at the center of the 250 *µ*m × 125 *µ*m simulation domain. The cell was allowed to grow to its homeostatic size within the initial 150 MCS. In simulations where we included a cell migration model, this model was deactivated during the initial 150 MCS.

### 2.4 Construction of random ECM networks

To construct a random ECM network with local fluctuations in fiber density, we generated a Perlin noise pattern periodic in *x* and *y* direction^33^. We used this pattern with values in the interval [0, 1] to bias the probability of picking a set of coordinates as starting position for ECM fibers. Specifically, we first sampled the *x*-coordinate of the center positions of each fiber from the marginal distribution in *x*-coordinates. Afterwards, the *y*-coordinate was sampled from conditional distribution obtained for the realized *x* value. The direction of the fibers was randomly chosen with no preferred direction. Following previous work^12^, each fiber in this network was represented by a series of beads connected through harmonic distance and angular springs calibrated to represent collagen fibers, with crosslinking bonds connecting different fibers implemented as linear harmonic springs. For distributing crosslinks across the domain, we distinguished between *high-* and *low-density* regions with a threshold value of *p*(*x, y*) = 0.5 in the original Perlin noise pattern. To avoid formation of barriers that bridge two high density regions, we prevented crosslink formation in the low density region. Both cell and ECM models were periodic in both *x* and *y* directions. An alternate method used in some simulations consisted in randomly sampling pairs of fibers in close proximity to create a crosslink between two fiber beads, as previously described ^12^. To avoid rigid body translation of the network, the beads close to maxima of the high density regions of the Perlin noise pattern were held fixed.

Simulations were initialized without cells. Then, in the first MCS of the cell simulation, all fiber positions were reported to CPM and cells were seeded as single lattice sites and allowed to expand to their homeostatic size for the first 150 MCS, after which the cell migration model was activated. To avoid cells initializing in high density regions, they were seeded only to the low density region. In simulations with multiple cells, a position in the Perlin noise pattern was sampled with a probability weighted inversely to local ECM density. At the sampled position, we subtracted a circular Gaussian blur of the local mean value to generate an area of low fiber density that was used as initial seeding location for cells.

### 2.5 Cell aspect ratio calculation

The cell aspect ratio was calculated as the ratio of radii of gyration obtained from the inertia tensor of the cell. Assuming a constant cell area and an elliptical cell shape, an undeformed channel would result in an aspect ratio of 4*A*_0_/(*πw*^2^), where *w* is the channel width and *A*_0_ is the homeostatic cell area of the CPM.

### 2.6 Model parametrization

To set a consistent timescale in both models, the cell migration parameters of the Act cell migration model were calibrated to the persistent random walk of T-cells obtained from literature data^34^ (for details see Supplementary Information, Sec. 5). From this calibration, we obtained a temporal scale of 138 MCS to 1 minute. The ECM model was integrated with a timestep of Δ*t* = 10*^−^*^3^ seconds, thus, one MCS consists of 436 integration steps of the Brownian dynamics simulation. A spatial scale consistent with prior work was used where each lattice site side length was considered equivalent to 0.25 *µ*m^12^.

To calibrate ECM parameters and forces in the surface force model, we relied partly on previous estimations of collagen fiber dimensions and mechanics based on published literature^12^. Additionally, the stiffness and viscosity of deformable ECM in microchannel simulations were tuned to represent a gel with a Young’s modulus of 1 kPa corresponding to confining matrices^35–37^ and relaxation time of 90 seconds^38,39^ (for details see Supplementary Information, Sec. 6).

Unless specified otherwise, simulations use the default parameter values in Table 1.

## 3 Results

### 3.1 Simulated cells can push and be pushed by the matrix

We developed the surface force model, which uses membrane beads to couple the on-lattice CPM simulation with the off-lattice ECM simulation (Fig. 1a). Forces between cell membrane and ECM beads bias the probability of CPM copy attempts (Fig. 1b-c). Additionally, a raster on ECM fibers forbids low-probability copy attempts that could generate physically non-permitted overlaps between cell and ECM (Fig. 1d). To assess the extent of bidirectional cell-ECM interactions, we assigned a purely repulsive interaction potential that simulates cell pushing forces (Fig. 1e). The repulsive interactions we modelled are comparable in magnitude to pushing forces measured at the protruding lamellipodial front of fish keratocytes, i.e. 0.4 nN *µ*m*^−^*^1^ membrane length^42^.

**Figure 1:**
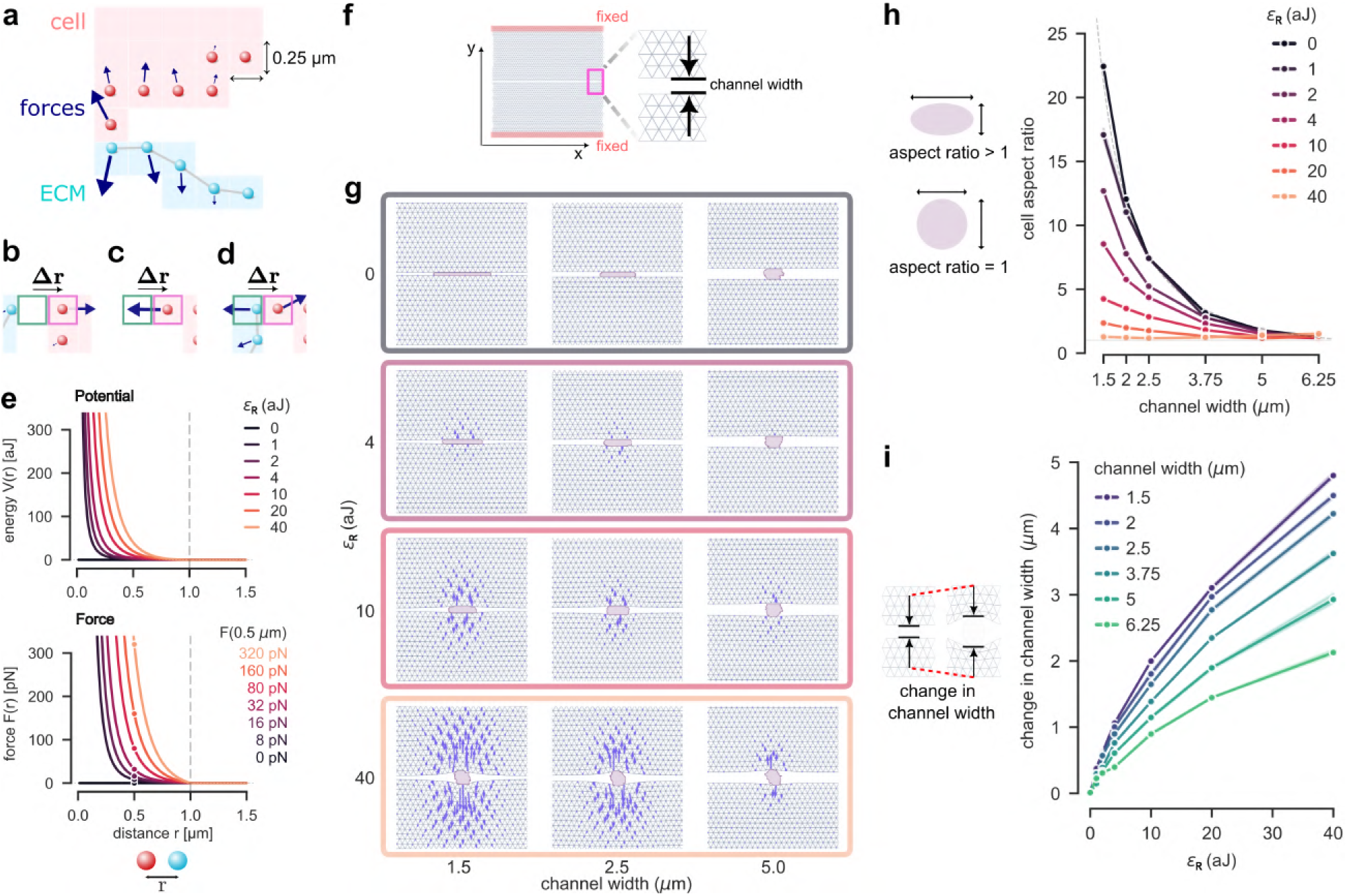
The surface force model enables the CPM to push and be pushed by the ECM. **a.** Schematic of surface force model between CPM cell (pink) and ECM beads (cyan). ECM beads are connected by bonds (gray); their position is mapped to the CPM discretization (light blue). Note that for illustration purposes the scale of forces is qualitative and ECM bonds were made shorter than in simulations. CPM copy attempts become more favourable when the copy attempt direction Δ*r* aligns with forces (**b**), and less favourable when Δ*r* opposes forces (**c**). Copy attempts involving rasterized ECM fiber positions are categorically forbidden (**d**). **e.** Top graph shows repulsive interaction potentials with varying *ε_R_* used to model pushing forces. Bottom shows corresponding force-distance relations and the amount of pushing force at a distance of 0.5 *µ*m. **f.** Simulation setup with two compliant triangular networks periodic in the x-direction, separated by a channel. Three layers of beads close to the top and bottom boundaries were fixed in place. The simulation box size was 250 *µm* × 125 *µm* (width × height). **g.** Representative snapshots showing cells with different pushing strength (*ε_R_* values) in channels of varying width. Purple arrows indicate displacement of a subset of ECM beads with respect to initial position, enlarged five times for visibility. Outlines correspond to colors in e. **h.** Aspect ratio as a function of cell strength and channel width. Lines are averages of three simulation replicates, shaded area represents interquartile range. Dashed gray line indicates analytical relationship 4*A*_0_/(*πw*^2^). **i.** Channel deformation as a function of cell strength and initial channel width. Lines are averages of three simulation replicates, shaded area represents interquartile range.

Mimicking a common experimental setup^43^, we placed cells in a simplified ECM environment: a rectangular channel surrounded by compliant matrix (Fig. 1f) with a single cell at the center of the simulation domain. We tested the effect of varying channel width and cell pushing force, set by the parameter *ε_R_* (Fig. 1e). When cells were unable to exert any force (*ε_R_* = 0) they adapted to the shape of the channel (Fig. 1g). As expected, in this regime the cell aspect ratio closely followed the analytical expression for each of the tested channel widths (Fig. 1h, dashed line). This regime represents an extreme scenario, that our model nonetheless accommodates by forbidding copy attempts into the matrix. As we increased *ε_R_*, cells were able to push away the matrix to approach their homeostatic rounded shape, resulting in an aspect ratio closer to 1 (Fig. 1g-h, Movie 1). ECM displacement was largest in narrow channels where confinement was maximal (Fig. 1g,i). Intuitively, this can be understood as the combined effect of the surface force model and the baseline CPM’s hydrostatic pressure and cortical tension balance terms. Pushing of the ECM enabled by the surface force model creates space for potential new copy attempts by displacing ECM fibers. Subsequently, the terms of the baseline CPM drive cell expansion into this space, since energy gradients for copy attempts (and hence local forces acting on the cell membrane^44^) will be largest in the direction opposing confinement. Forces in the matrix propagated through both the top and bottom networks and decayed elastically in proportion to the force exerted by the cell, as reflected by bead displacement and the change in channel width (Fig. 1g,i). Elastic decay is expected, as the network on each side of the channel is highly connected. In short, the surface force model makes it possible for the CPM cell to push and be pushed by the ECM, simulating bidirectional mechanical interactions.

### 3.2 Cell pushing on ECM aids migration in confining environments

We next leveraged our microchannel simulation setup to study cell migration in confinement. The baseline CPM, consisting of interfacial adhesion, cell area and perimeter homeostasis (Fig. 2a), does not exhibit any preferential direction of motion ^24^. To stimulate unidirectional cell migration to the right-hand side of the simulation box, we made use of a chemotaxis model, which biases copy attempt probabilities towards a higher concentration of chemoattractant (Fig. 2b). We also incorporated a minimal model of cell migration, the ‘Act migration model’, which simulates actin-based protrusion activity, exhibits spontaneous self-polarization, and recapitulates lamellipodial migration dynamics^15,26^. The model works with a simple positive feedback loop on an activity field mapped to the cell, where newly added cell protrusions locally bias the formation of more protrusions, and activity levels decay over time (Fig. 2c). We parametrized these models with data from T cells of the immune system^45^. Specifically, we applied a linear chemoattractant gradient along the horizontal direction set to 4 × 10*^−^*^3^ [concentration units]/*µ*m (brackets indicate arbitrary units). This chemotactic gradient was chosen such that in absence of confinement, cells with the Act migration model moved with a speed of 6 *µ*m/min^46^.

**Figure 2:**
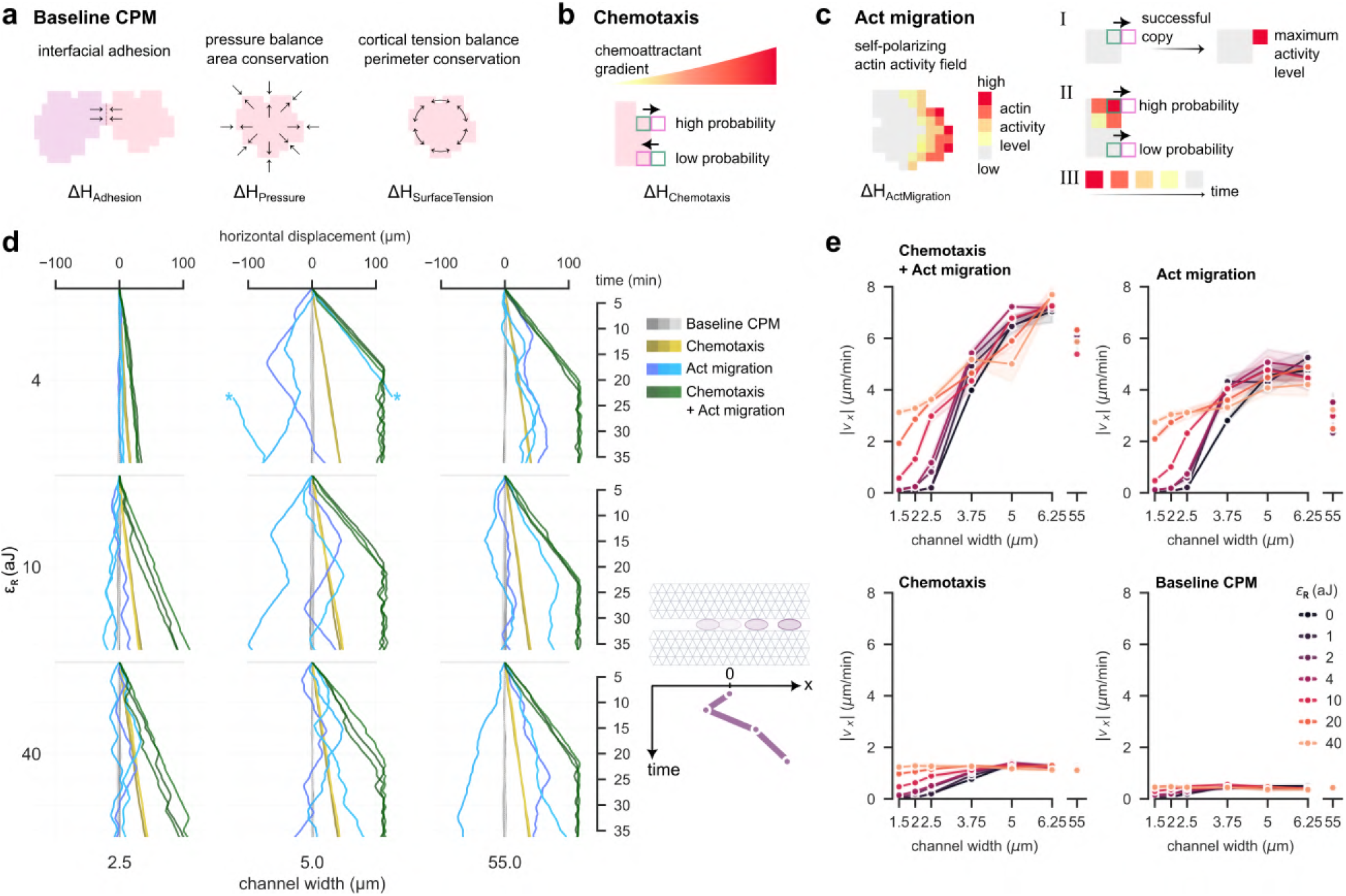
Cells pushing more strongly move faster through narrow channels. **a.** In the baseline CPM, the biophysical forces determining cell shape are interfacial adhesion, pressure balance, and cortical tension balance. **b.** Chemotaxis biases copy attempts towards higher chemoattractant concentrations. **c.** The Act cell migration model tracks an actin activity field inside the cell. The field forms by three rules: I) Newly gained cell sites are assigned maximum actin activity levels; II) Actin activity increases copy attempt success rates in the local neighbourhood; III) Actin activity levels decay over time. **d.** Horizontal displacement tracks in simulations varying channel width, cell pushing force *ε_R_*, and the presence of chemotaxis or the Act migration model. Color shades represent cells from replicate simulation runs. Note that due to the periodic horizontal boundary, some tracks appear discontinuous (marked with *). **e.** Average speed in the timeframe from 5 to 15 minutes extracted from the simulations shown in d. Lines are averages of simulation replicates, shaded area represents interquartile range.

As expected, in control simulations using only the baseline CPM (i.e. without chemotaxis and Act migration models), the horizontal position of the cell centroid moved slowly by stochastic motion (Fig. 2d, ‘Baseline CPM’). The average horizontal speed of the cell centroid was under 1 *µ*m/min regardless of confinement (Fig. 2e, ‘Baseline CPM’). When chemotaxis was added on top of the baseline CPM, this created a steady migration to the right-hand side of the simulation box (Fig. 2d, ‘Chemotaxis’). By reducing stochastic fluctuations to the left and encouraging ones to the right, the average horizontal cell speed increased to slightly above 1 *µ*m/min in wider channels (Fig. 2e, ‘Chemotaxis’). Consistent with earlier quantitative studies^15^, the Act migration model in isolation exhibited a persistent random walk, with cells migrating in a given direction for several minutes before changing their orientation (Fig. 2d, ‘Act migration’). The average horizontal speed of cells was between 3 and 5 *µ*m/min in wide channels (5-6.25 *µ*m; Fig. 2e, ‘Act migration’). When combining both the Act migration model with the chemoattractant field, cells moved fast and consistently to the right side of the simulation box until they reached the maximum of the chemoattractant gradient near the right edge of the periodic simulation box (Fig. 2d, ‘Chemotaxis + Act migration’, Movie 2). In this condition, cells attained the largest average cell speeds of up to 7 *µ*m while migrating up the gradient (Fig. 2e, ‘Chemotaxis + Act migration’).

Across all these conditions, narrowing the channel width led to a reduction in cell speed, an effect that was enhanced by reducing cell pushing force *ε_R_*. In very narrow channels (<2.5 *µ*m) weak cells became entirely stalled (Fig. 2e). A major underlying cause for slowdown in narrow channels was that confinement led to cell elongation which increased cell cortical tension (modelled via the surface tension term Δ*H*_SurfaceTension_ that results in perimeter conservation). Essentially, when the cell cortex was overextended, cell protrusions were inhibited, and without protrusions translocation became impossible. Indeed, cell stalling in narrow channels could be prevented by increasing cortical fluidity, achieved by reducing the parameter *λ*_SurfaceTension_ (Supp. Fig. 1a-c). Vice-versa, we could recapitulate a reduction in migration speed simply by increasing the cortical stiffness (Supp. Fig. 1d-e). Interestingly, in simulations with the Act migration model, confinement in wide channels enhanced cell speed compared to unconfined environments (compare channel widths 5 – 6.25 *µ*m to the control unconfined condition of 55 *µ*m). Lack of confinement allowed cells to produce protrusions in the vertical direction, which effectively reduced horizontal speed. This effect occurred regardless of the presence of a biasing chemoattractant field. Thus, by limiting lateral exploration, confinement promoted fast unidirectional migration.

### 3.3 Pulling forces at the protruding edge reduce migration speed

During cell migration in confinement, cells can dynamically switch between pushing-dominated and pulling-dominated interactions with their surroundings^11,32^. We wondered how introducing such a dynamic regulation of the surface force model would impact cell migration. We took advantage of the spontaneous and dynamic cell polarization of the Act migration model to generate a dynamic on-the-fly assignment of potentials to a subset of membrane beads during the simulation. Specifically, regions of the cell with an Act level at least 25% of the maximum activity level were assigned to attractive potentials that generate pulling forces, while other cell regions defaulted to pushing-type repulsive potentials (Fig. 3a). Based on an initial parameter sweep, we parametrized the attractive potential with *ε_A_* = 400 aJ such that an individual membrane bead exerted a maximum pulling force of 474 pN and affected ECM beads up to a distance of 1.5 *µ*m (Fig. 3b). Since the interaction ranges of multiple membrane beads overlap, a single ECM bead near the cell’s contractile front experiences a larger force. For comparison, focal adhesions exert forces in the 10–20 nN range ^47,48^, and similar contractile force magnitudes were measured in NK cells migrating in 3D collagen^8^.

**Figure 3:**
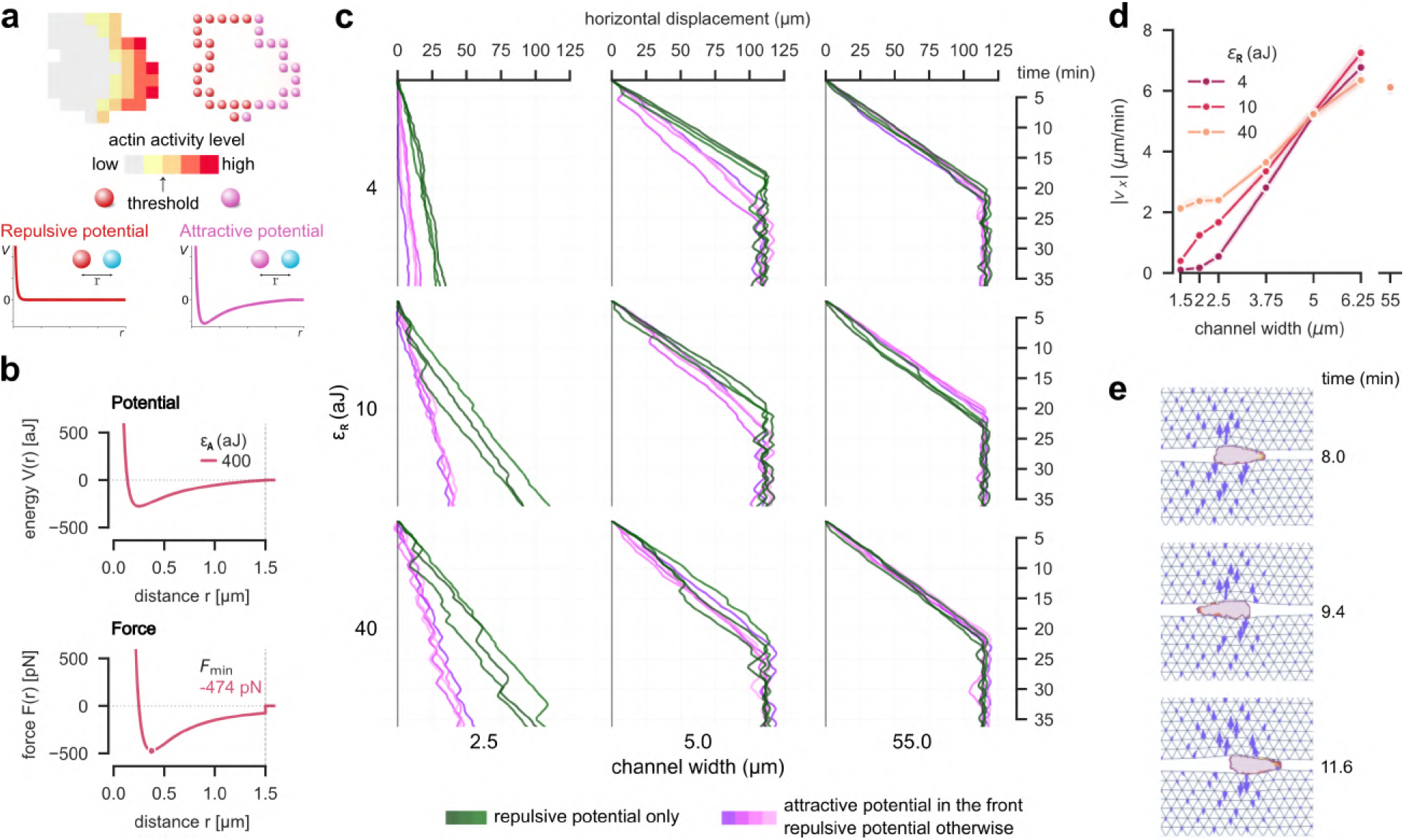
Cells with a pulling front exhibit oscillatory motion in narrow channels. **a.** The Act migration model activity field was used to dynamically assign a repulsive or attractive potential to membrane beads, resulting in cells with a contractile migratory front. **b.** Attractive interaction potential used to model pulling forces (top) and corresponding force-distance relation (bottom). The attractive force is given for the extremum. **c.** Horizontal displacement tracks in simulations varying channel width and cell pushing force *ε_R_* with cell pulling force *ε_A_* = 400 aJ. Color shades represent cells from replicate simulation runs. Note that data of cells using exclusively repulsive potentials are the same as in Figure 2 (shades of green, ‘Chemotaxis + Act migration’). **d.** Average speed in the timeframe from 5 to 15 minutes extracted from the simulations with contractile front shown in C. Lines are averages of all simulation replicates, shaded area represents interquartile range. **e.** Representative screenshots illustrating Act activity field repolarization and resultant oscillatory cell motion. Simulation with channel width of 2.5 *µ*m and repulsive cell strength *ε_R_* = 40 aJ. Purple arrows indicate displacement of a subset of ECM beads with respect to initial position, enlarged five times for visibility.

Surprisingly, a contractile cell front reduced cell migration speed at all tested channel widths, regardless of the magnitude *ε_R_* of the repulsive pushing potential outside the contractile front (Fig. 3c-d, Movie 3). Increasing the magnitude *ε_A_* of the attractive potential further reduced cell migration speed, while decreasing this value restored cell migration speed (Fig. 2a-c). In control simulations without confinement, there was no difference in migration speed between cells using exclusively repulsive potentials compared to cells with a contractile front (Fig. 3c, rightmost column corresponding to channel width of 55 *µ*m). Intriguingly, at the highest repulsive potential, *ε_R_* = 40 aJ, in narrow channels, cells with a contractile front showed clear oscillatory motion on the timescale of minutes, much faster than expected for the Act model persistence time (Fig. 3c, bottom left panel). Closer inspection of the simulations revealed that the cell’s contractile front pulled the channel walls toward the midline, narrowing the channel directly ahead while the cell deformed into a wedge shape (Fig. 3e). Subsequently, the front, unable to advance into the narrow opening, lost its polarization, resulting in repolarization and motion in the opposite direction. This process of channel narrowing and reversal of cell polarity repeated, resulting in oscillatory cell motion. The bias towards rightward motion resulted solely from the imposed chemoattractant gradient, and indeed without chemotaxis oscillations persisted without meaningful translocation from the starting position (Supp. Fig. 3a-e, Movie 4). Thus, the reduced migration speed of cells with a contractile front was a result of two phenomena: First, the mutual attraction between contractile membrane beads and the ECM biased cells to move along the vertical axis to adhere to the channel walls, thereby reducing their horizontal motion. Second, cells pulled channel walls toward the midline, resulting in a narrower channel that triggered repolarization of the Act activity field. This second mechanism gave rise to oscillatory motion in narrow channels. In these simulations, a bidirectional feedback emerged between the cell-internal signalling dynamics modelled by the Act activity field, cell forces modelled by the surface force model, and the surrounding ECM channel mechanics.

### 3.4 Paths carved by pushing cells enable multicellular migration

Interstitial ECM *in vivo* consists of collagen networks of varying density. We wondered how the surface force model combined with the Act migration model would behave in this more complex confinement geometry without a chemoattractant gradient. We constructed a random ECM network with predefined fluctuations in fiber density following a noise pattern periodic in *x* and *y* direction (Fig. 4a). Fibers in high density regions were crosslinked to saturation, while low density regions were left uncrosslinked. We then introduced a single cell into the network in a region of low local ECM density. Simulations using exclusively repulsive potentials, i.e. in the pushing-dominated regime, showed that the area that cells explore increases with pushing force (Fig. 4b). Weak cells, with low values of *ε_R_*, only explored regions in the immediate proximity of their starting position. At higher pushing forces, cells explored the entire lower density region of the ECM but remained unable to cross into the crosslinked high density regions. In contrast, in control simulations without confinement, cell tracks covered the plane. Qualitatively, this pattern did not change when we altered the crosslinking method to connect any randomly chosen close pair of fibers: With increasing pushing force, cells explored larger areas of the network (Supp. Fig. 4a-b, Movie 5). Similar to our simulations with the microchannel geometry, we observed that the ECM induced repolarization of the Act field. In particular, repolarization occurred when cells collided with locally dense or highly crosslinked ECM, causing cells to change course and continue their exploration in more permissive ECM. During their exploration of the network, cells displaced loosely connected parts of the ECM, thereby carving low-density channels lined by accumulated fibers (Fig. 4c, Supp. Fig. 4b, Movie 5).

**Figure 4:**
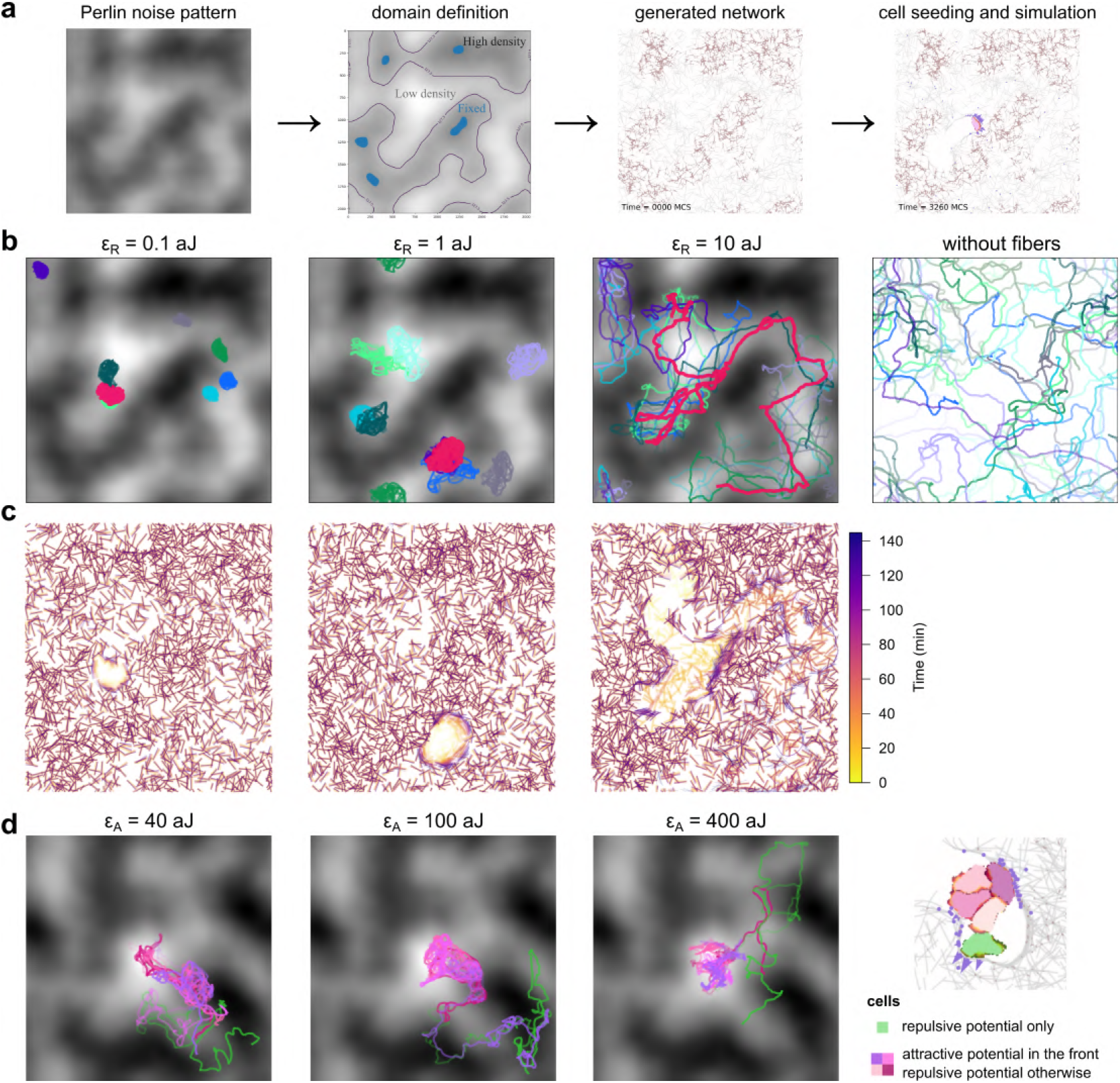
Pushing cells carve paths in ECM networks. **a.** ECM network generation. Based on the intensity values of a Perlin noise pattern, we defined regions of density higher than a threshold (blue) to mechanically fix particles, thereby preventing rigid body displacement of the entire network. Contour lines demarcate boundary between high and low density areas, which were used in some simulations to define regions of crosslinking. The sampling of fiber positions was based on the Perlin noise pattern. **b.** Overlay of cell tracks from multiple simulations with unique colors. Note that a new, unique random ECM network was generated for each simulation, all sampled on the same underlying noise pattern. The network was crosslinked only in high density regions as defined in panel A. Cells were seeded in low density regions. All cells used exclusively repulsive potentials and the Act migration model without chemotaxis. **c.** Overlay of fiber positions colored by time to illustrate how cells displaced ECM. Simulations correspond to the red cell tracks shown in b. **d.** Cell tracks of multicellular simulations, each with one cell using exclusively repulsive potentials, and four cells using attractive potentials in the front. Each panel corresponds to one simulation. Inset on the right shows a simulation snapshot with cell in green using pushing-dominated migration being trailed by four cells with pulling front. In all simulations, the ECM was crosslinked at random locations. The following parameters were changed to increase cell-cell adhesion and prevent fragmentation: *J*_Cell*−*Medium_ = 20, *λ*_SurfaceTension_ = 5.

Simulations with cells switching between pushing-dominated and pulling-dominated potentials as a function of the Act activity field displayed a different pattern (Supp. Fig. 4c-d, Movie 6). Here an opposite trend emerged compared to pushing-dominated cell migration: As *ε_A_* increased, the area explored by cells decreased. This pattern emerged due to cells pulling ECM towards their migratory front, locally accumulating fibers. In turn, this locally densified ECM induced cell repolarization, and over time multiple rounds of fiber accumulation and repolarization led to cells becoming surrounded by a halo of ECM around their entire perimeter. We then wondered if cells using pushing-dominated potentials could create a path of least resistance to aid motion of cells with a pulling front. We modified our setup to initialize one cell using pushing-dominated potentials and four cells using a pulling front in the same simulation. In contrast to simulations where contractile-front cells were isolated, in these simulations these cells were able to explore the network by directly adhering to or following the paths opened by the cell migrating in the pushing-dominated regime (Fig. 4d, Movie 7). Thus, in a multicellular ensemble, a single cell able to open up a path is sufficient to enable other cells in a cluster to migrate in a complex ECM geometry. Of note, aside from the parametrization of the surface force model, all cells were identical with no preferred migratory direction. These results imply that differential force-based interactions between cells and the ECM are sufficient for collective migratory behaviour reminiscent of leader-follower dynamics observed in developmental and disease contexts.

## 4 Discussion

Cell migration in its physiological context is intrinsically linked to biomechanical interactions with the surrounding ECM, and cells can dynamically switch between migratory strategies. The molecular and biophysical underpinning of these transitions is still not fully understood, much less how time-varying properties of the ECM such as viscoelastic properties or cell-mediated remodelling feed back on these regulatory processes^11,49^. Theoretical and computational modelling can address mechanistic hypotheses and explore time-varying dynamics, but, in order to do so, models must appropriately represent the right level of biological detail with biophysical fidelity. Here, we developed the surface force model to couple a cellular Potts model (CPM) with a bead-spring model of ECM, and demonstrated its versatility in simulating both pushing and pulling forces. Our approach explicitly handles steric interactions between a cell and its surrounding ECM, and also between ECM fibers themselves, enabling modelling of cell migration in confining environments.

After parametrization with immune cell migratory data and viscoelastic properties of hydrogels, we simulated unidirectional cell migration in a confining microchannel with compliant ECM. Our simulations showed that narrowing channel width decreased cell speed. This effect of channel narrowing could be partly overcome by increased cell pushing forces. Furthermore, we observed that broader channels increased cell migration speed compared to unconfined cell migration. A similar biphasic relationship between migration speed and channel width was observed in breast cancer cells in microchannels^50,51^. In our model, the mechanistic underpinning of this phenomenon is twofold: Narrow channels impose strong cell elongation, and thus the flexibility of the cell cortex becomes limiting, reducing the cells’ ability to produce protrusions. Broader channels impose less cortical stress, but prevent unproductive cell meandering, and thereby stimulate steady unidirectional migration. Similar canalization is also observed on linear micropatterns without explicit physical confinement, where cells migrate faster than in the 2D plane^52^.

Repeating the microchannel simulation with cells that exert pulling forces at the front consistently reduced migration speed. This aligns with observations that mesenchymal migration, which relies on adhesion-based contractile forces, is generally slower than pushing-dominated migration modes such as blebbing^1,49^. In our simulations, cells pulling on the compliant channel walls led to local channel narrowing, similar to fibrosarcoma or breast cancer cells confined in collagen microchannels^51,53^. This demonstrates that our model is capable of representing the biophysics of both cell-ECM pulling and pushing.

To our surprise, some parameter combinations, namely strong pushing in the cell body with strong pulling at the cell front, resulted in oscillatory motion in narrow channels. This oscillation was an emergent property of the regulatory loop between Act migration model, the surface force model, and ECM confinement that resulted in repeated loss and regaining of front-back cell polarity. To our knowledge, such oscillatory motion has not been reported in microchannels, but similar oscillatory motion occurs in other types of confinement^54^ where it has been linked to the interplay of adhesion, polarity, and confinement geometry^55^. The Act migration model is a minimal model that phenomenologically captures dynamics of small Rho-family GTPases Rac1/RhoA whose mutual antagonism determines front-rear cell polarity and orchestrates lamellipodial migration^15,26^. Thus, our observations of emergent oscillations support a mechanistic explanation wherein ECM confinement repeatedly triggers loss of front-rear polarity, stimulating repolarization in the opposing orientation and hence reversal of migration direction.

In simulations with complex ECM, strongly pushing cells displaced loose ECM fibers carving paths in their wake while extensively exploring the network, but steering clear of highly dense or highly crosslinked areas. This recapitulates observations in immune cells which choose the path of least resistance^56^, preferentially migrating in sparse ECM^57^ and in ECM with low crosslink density^58^. Moreover, migration of T cells can be blocked by dense crosslinked ECM^58^. This likely stems from the fact that these cells generally do not engage in matrix degradation and use pushing forces driven by localized actin polymerization to displace ECM to facilitate their migration^7^.

When we simulated cells with a contractile front, they locally remodelled the ECM by pulling in fibers towards themselves, effectively self-confining by creating a barrier to their own migration. This highlights the importance of matrix degradation for pulling-dominated cell migration. Indeed, mesenchymal cells form pseudopods (termed invadopodia in cancer contexts) which pull the ECM towards their cell body where it can be digested by membrane-tethered matrix metalloproteinases^59,60^. In the absence of such degradation, our model predicts that cells self-confine, consistent with findings that blocking enzymatic degradation prevents cell migration in small-pored ECM^59^.

When we mixed cell populations, the paths opened by pushing cells could serve as tracks for pulling cells, enabling their migration deeper into the network. This is reminiscent of leader-follower dynamics in cancer models, where tunnels carved by cancer-associated fibroblasts enable cancer cells to follow in their tracks^61^. Interestingly, in these experiments, the fibroblast-carved tunnels accumulated dense ECM on their sides^61^, which we also observed in our model. Thus, steric interactions alone explain this lateral matrix accumulation without requiring matrix degradation or deposition. Given this insight, we can interpret the experimental observations as the result of a pull-degrade-push cycle: First, pulling on the matrix exposes target sites for enzymatic degradation^60^, then degradation generates loose ECM fibers, and finally these are pushed aside creating dense track walls. This example illustrates a central advantage of theoretical approaches: isolating mechanisms that cannot be manipulated independently in experiments, such as physical cell–ECM interactions, and revealing their contribution to complex dynamical processes.

### 4.1 Limitations

Although our simulations captured the synergy between actin polymerization-driven lamellipodial migration and bleb-based hydrostatic protrusions^32^, in pulling-dominated cell migration the surface force model antagonized Act model lamellipodial migration, completely preventing cell displacement in complex ECM environments. This contrasts with our knowledge of pulling-dominated mesenchymal migration^1,6^. We identify two reasons for this discrepancy: First, our simulations did not include matrix degradation. Second, more critically, the Act model may be too strongly specialized for formation of a broad lamellipodial front. Fibroblasts, a prototypical mesenchymal cell, migrate by extending several thin pseudopods, each independently attaching to and pulling on the ECM^6^. Subsequently, cells propel their cell body forward by protrusions triggered by repetitive anterior contractions^6^, suggesting a cycle of pseudopod extension, pulling, and cell front protrusion. Moreover, these observations indicate a spatial segregation of contractile pseudopods and protruding domains at the cell front not captured by the Act model. Many alternative cell migration models have been developed in the CPM^62–65^, and limitations of the Act model for pseudopod-driven migration were noted before^62^. Future work could explore how the distribution and dynamic regulation of pushing- and pulling-dominated forces on the cell surface function in cell migration.

Of note, our hybrid model lacks a representation of the nucleus, a critical determinant of cell migration in strong confinement (pore size <2 *µ*m)^49,59,66^, and there is no internal cytoskeleton model that could propagate forces inside the cell. Addressing these limitations in future work will be necessary to represent how internal cell mechanics interplay with external cell-ECM mechanics.

Finally, although for computational efficiency our simulations were restricted to two dimensions, the surface force model is readily generalizable to three dimensions.

### 4.2 Conclusion

The surface force model enables force-based simulations of cell–ECM mechanobiology while retaining the versatility of CPMs. In addition, the spatiotemporal dynamics of these forces in the model can be regulated by models of intracellular signalling, as we show using the Act model. As demonstrated in our simulations of microchannels and complex ECM networks, our model can uncover emergent dynamical phenomena that are challenging to dissect experimentally, such as plastic ECM deformation in networks, confinement-induced front-rear polarity reversal, and behaviour reminiscent of leader-follower dynamics emerging from multicellular heterogeneity. Thus, the surface force model can serve as a discovery platform to investigate mechanistic links between molecular signalling, cell force-generation, and cell-ECM mechanobiology in physiological functions from development to disease.

## Author contributions

S.S. developed the software, performed simulations, and developed data analysis pipelines. E.T. conceived the study, supervised research, and acquired funding. S.S. and E.T. jointly designed figures and wrote the manuscript.

## Code availability

Source code is available in the following repository: https://github.com/ComputationalAnimalDevelopment/TST_surface_force_model

## Acknowledgement

This work was funded by the Dutch Research Council (NWO) grant “Inside the matrix: Modelling cell-matrix mechanics to predict cell migration modes in cancer metastasis” (grant number VI. Veni.222.323; Grant ID: https://doi.org/10.61686/FQMYY59036). We thank Koen Keijzer and Roeland M. H. Merks for providing the code for the Act migration model. We thank Lourens Veen from the Netherlands eScience Center for assistance with MUSCLE3 code.

## Supplementary Figures

**Supplementary Figure 1:**
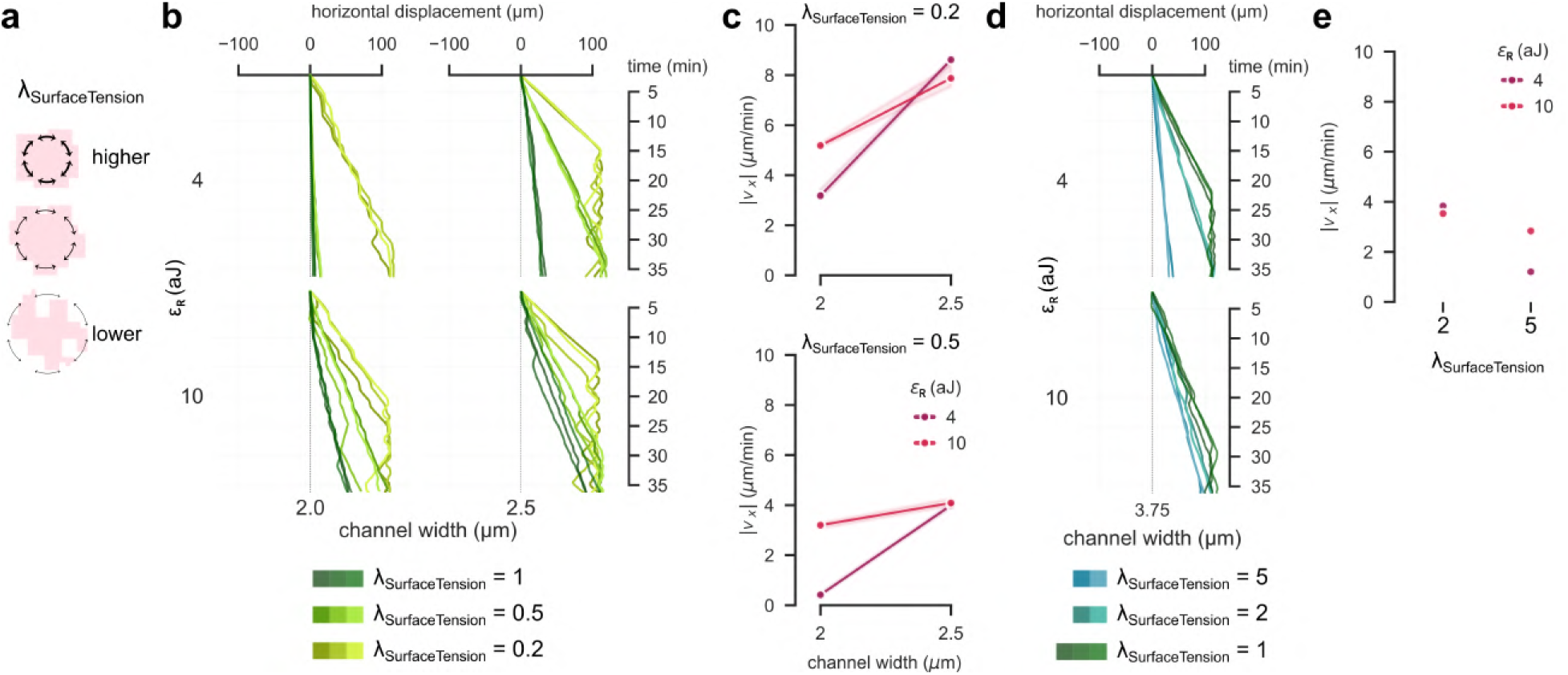
Reduced cortex rigidity prevents cell stalling in narrow channels. **a.** The surface tension term Δ*H*_SurfaceTension_ models cortical tension balance. A higher value of the parameter *λ*_SurfaceTension_ drives cells towards a rounded, inflexible shape, while lower values of this parameter allow cells to deform. **b.** Horizontal displacement tracks in simulations varying channel width and cell pushing force *ε_R_* and *λ*_SurfaceTension_, where *λ*_SurfaceTension_ = 1 is the reference value. **c.** Average speed in the timeframe from 5 to 15 minutes extracted from the simulations shown in b. Lines are averages of simulation replicates, shaded area represents interquartile range. **d.** Horizontal displacement tracks in simulations varying cell pushing force *ε_R_* and *λ*_SurfaceTension_, where *λ*_SurfaceTension_ = 1 is the reference value. **e.** Average speed in the timeframe from 5 to 15 minutes extracted from the simulations shown in d. Averages of simulation replicates.

**Supplementary Figure 2:**
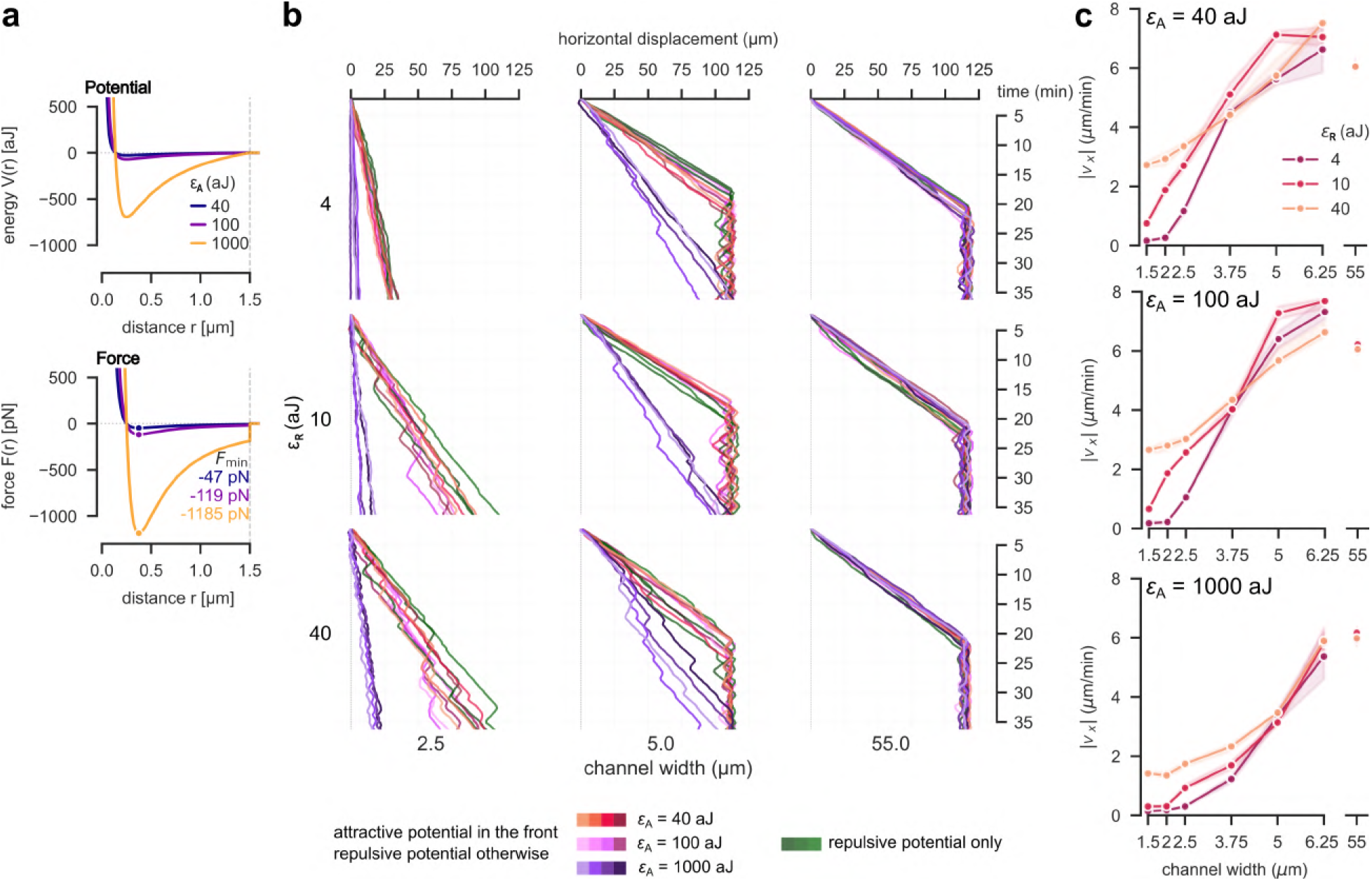
Increased cell-matrix pulling correlates with slower cell speed in channel confinement. **a.** Attractive interaction potential (top) and corresponding force-distance relation (bottom). The attractive force is given for the extremum. **b.** Horizontal displacement tracks in simulations varying channel width and cell pushing force *ε_R_* with cell pulling force *ε_A_* = 400 aJ. Color shades represent cells from replicate simulation runs. Data of cells using exclusively repulsive potentials are the same as in Figure 2 (shades of green, ‘Chemotaxis + Act migration’). **c.** Average speed in the timeframe from 5 to 15 minutes extracted from the simulations with contractile front shown in b. Lines are averages of all simulation replicates, shaded area represents interquartile range.

**Supplementary Figure 3:**
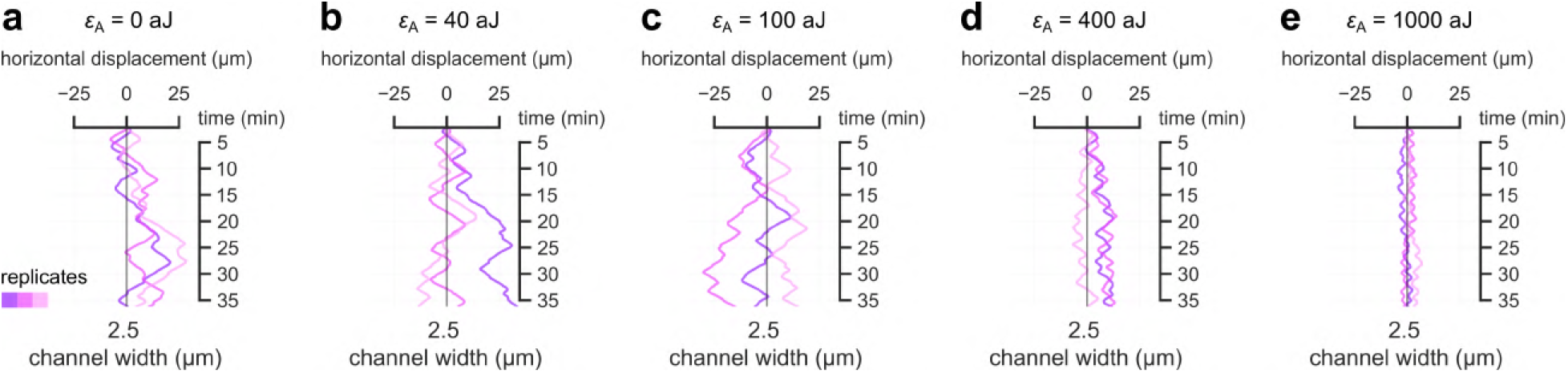
Cells show oscillating motion with high pulling forces in narrow channels. Horizontal displacement tracks with the Act migration model but without chemotaxis using cell pulling force *ε_A_* = 0 aJ (**a.**), *ε_A_* = 40 aJ (**b.**), *ε_A_* = 100 aJ (**c.**), *ε_A_*= 400 aJ (**d.**), *ε_A_*= 1000 aJ (**e.**). Color shades represent cells from replicate simulation runs. At low pulling forces, the persistence time emerging from the Act model parametrization is the main driver of changes in cell directionality at a scale of ten minutes. At high pulling forces, oscillatory motion in the timescale of minutes emerges.

**Supplementary Figure 4:**
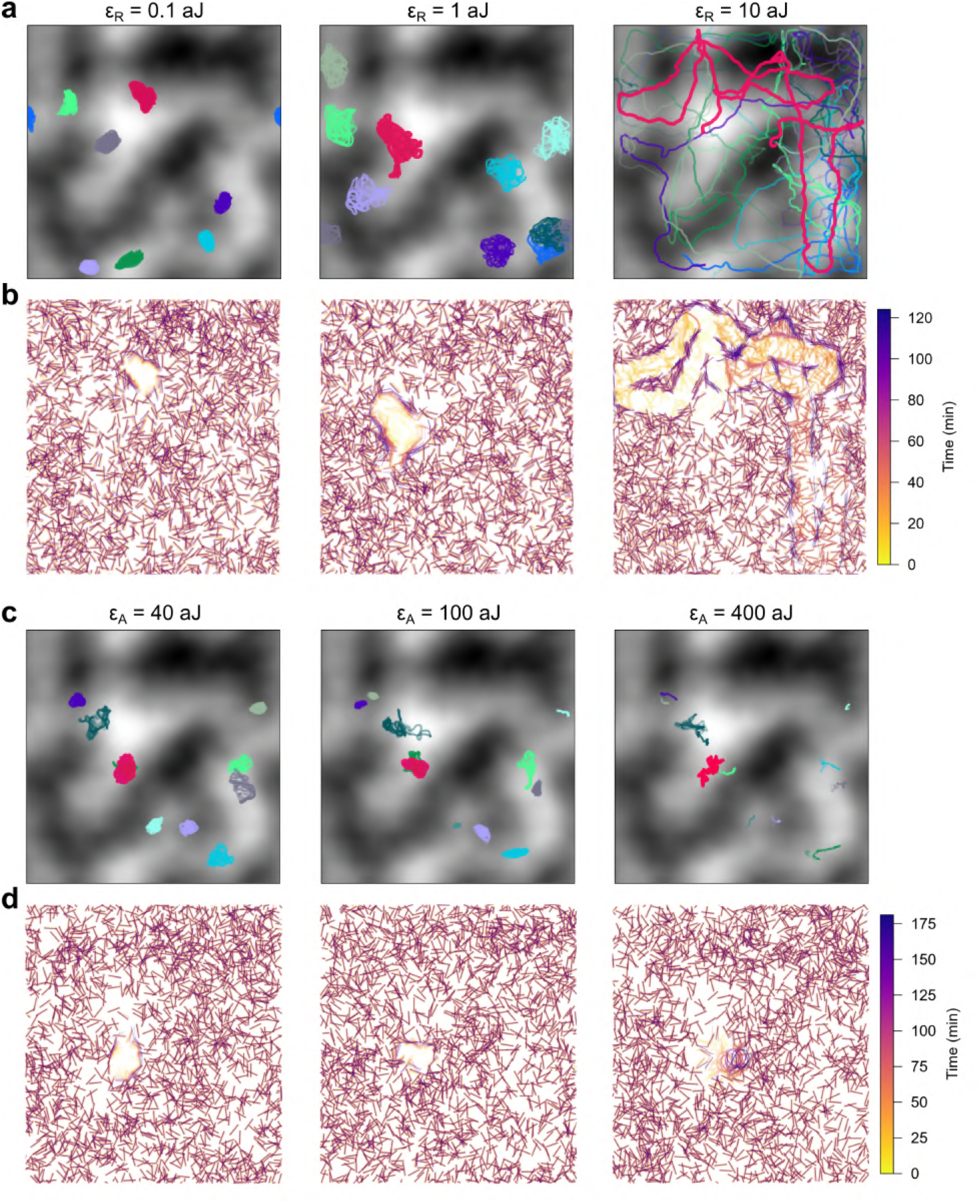
Cells with a pulling front remain confined in complex ECM. **a.** Overlay of tracks generated by cells in multiple simulation replicates, each shown in a different color. Cells were seeded in low density regions. All simulations used exclusively a repulsive potential for the surface force model and did not include chemotaxis. **b.** Overlay of ECM fiber positions colored by simulation time to illustrate how cells displaced ECM. The simulations correspond to the red cell tracks shown in a. **c.** Overlay of tracks generated by cells in multiple simulation replicates, each shown in a different color. All simulations used an contractile front with an attractive potential for the surface force model and did not include chemotaxis. Parameter *λ*_SurfaceTension_ was set to 5. Simulations in a and c each used a random ECM network generated based on the same underlying noise pattern. The network was crosslinked by randomly sampling pairs of fibers in close proximity. Cells were seeded in low density regions. **d.** Overlay of ECM fiber positions colored by simulation time to illustrate how cells displaced ECM. The simulations correspond to the red cell tracks shown in c.

## Supplementary Movies

Movie 1: **Cells differentially apply force on constricting channel walls depending on** *ε_R_*. Composite video of twelve simulations. Each simulation starts with the seeding of a cell in the middle of a constriction with channel width indicated on top. Simulations correspond to data in Fig. 1g. Purple arrows denote ECM displacements with respect to initial timepoint, enlarged five times for visualization. Note that the simulated area was cropped for visualization.

Movie 2: **Chemotaxis and Act migration model synergise to propel cells forward.** Composite video of nine simulations. Each simulation starts with the seeding of a cell in the middle of a constriction with channel width indicated on top. The first row consists of simulations using only the chemotaxis model, the second row consists of simulations using only the Act migration model, and in the bottom row both models are active. Simulations correspond to data for *ε_R_* = 10 aJ in Fig. 2d. Purple arrows denote ECM displacements with respect to initial timepoint, enlarged five times for visualization. Note that the simulated area was cropped for visualization.

Movie 3: **ECM-pulling cell front hinders cell migration.** Composite video of nine simulations. Each simulation starts with the seeding of a cell in the middle of a constriction with channel width indicated on top. Each row consists of simulations using a different value of *ε_R_*, as indicated by labels on the left. Simulations correspond to data in Fig. 3c. Purple arrows denote ECM displacements with respect to initial timepoint, enlarged five times for visualization. Note that the simulated area was cropped for visualization.

Movie 4: **Strong ECM pulling on the cell front leads to emergent oscillatory motion.** Composite video of five simulations. Each simulation starts with the seeding of a cell in the middle of a constriction with channel width indicated on top. Each row consists of simulations using a different value of *ε_A_*, as indicated by labels. All simulations use a channel width of 2.5 *µ*m, and did not use chemotaxis. Simulations correspond to data in Supp. Fig. 3. Purple arrows denote ECM displacements with respect to initial timepoint, enlarged five times for visualization. Note that the simulated area was cropped for visualization.

Movie 5: **Cells push ECM to carve paths in the network.** Composite video of six simulations. Each simulation starts with the seeding of a cell in a network with density fluctuations generated from a noise pattern. Each column consists of simulations using a different value of *ε_R_*, as indicated by labels. In the top row, the ECM in high-density regions was saturated with crosslinks (shown in orange) while low-density regions were not crosslinked. In the bottom row, random fibers in close proximity were sampled for crosslinking in the entire domain. Simulations use the Act migration model but not chemotaxis, and correspond to some of the tracks in Fig. 4a and Supp. Fig. 4a. Purple arrows denote ECM displacements relative to 50 MCS prior, enlarged five times for visualization.

Movie 6: **Cells pulling on the ECM remodel their surroundings and remain confined.** Composite video of four simulations. Each simulation starts with the seeding of a cell in a network with density fluctuations generated from a noise pattern. Random fibers in close proximity were sampled for crosslinking in the entire domain. Each column consists of simulations using a different value of *ε_A_*, as indicated by labels. Simulations use the Act migration model but not chemotaxis, and correspond to some of the tracks in Supp. Fig. 4c. Purple arrows denote ECM displacements relative to 50 MCS prior, enlarged five times for visualization. Parameter *λ*_SurfaceTension_ was set to 5.

Movie 7: **A single pushing cell can facilitate multicellular migration.** Composite video of three simulations. Each simulation starts with the seeding of five cells in a network with density fluctuations generated from a noise pattern. Random fibers in close proximity were sampled for crosslinking in the entire domain. Each column consists of simulations using a different value of *ε_A_*, as indicated by labels. Simulations use the Act migration model but not chemotaxis. Purple arrows denote ECM displacements relative to 50 MCS prior, enlarged five times for visualization. Parameter *λ*_SurfaceTension_ was set to 5 and *J*_Cell*−*Medium_ = 20.

## Supplementary Information

### 5 Calibration of cell migration parameters

Migration parameters of the CPM cells were calibrated with experimental data of migratory immune cells by Liu et al.^34^. Specifically, the mean squared displacement (MSD) is calculated through^67^,

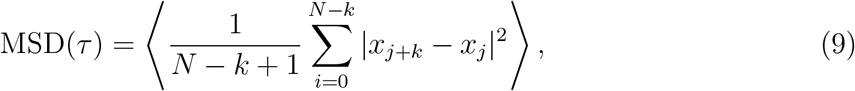

where *τ* = *k*Δ*t* is the time lag, *N* is the number of data points in each track, and ⟨·⟩ denotes averaging over 100 replicates. In each replicate a single cell is simulated in a periodic box without any fibers. The obtained MSD data is fitted to the Fürth model of the form,

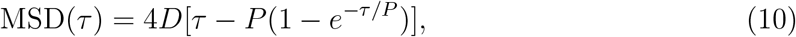

where *D* denotes the diffusion coefficient and *P* denotes the persistence time of the cell. The persistence time obtained from the simulations (in MCS) is set equal to 2.5 min reported by Liu et al.^34^, resulting in a time scale of 138 MCS per minute. The migration parameters, MAX_Act_ = 36 and *λ*_Act_ = 2.5*T*, were found to best match the experimental MSD data (SI Fig. 1).

### 6 Calibration of model timescale and viscoelastic characterization of the lattice model

We simulated a creep test to characterize the viscoelastic properties of the compliant walls in the microchannel simulations (SI Fig. 2). This is done to relate the input parameters of the triangular ECM model, i.e. spring constant *k_s_*, drag coefficient *γ*, and bond length *l*_0_ = 2.5 *µ*m to viscoelastic properties of the simulated networks. In this simulation, a constant vertical force, *f* = 1 nN, is applied to the network and kept constant throughout the simulation. This force magnitude is chosen consistent with typical scales of cellular forces^47,48^. The resulting time dynamics of the deformation, Δ*y*(*t*), resemble a Kelvin-Voigt model with the form

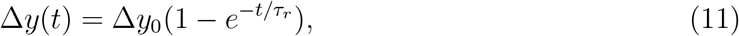

where Δ*y*_0_ denotes the final equilibrium displacement and *τ_r_* denotes the relaxation time of the network, which is a measure of the viscosity of the network. Given the periodic boundary conditions (SI Fig. 2a), the elastic deformation Δ*y*_0_ is given by

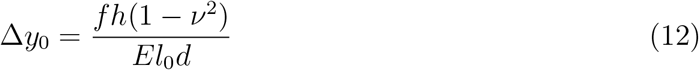

where 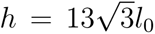 is the height of 26 deformed lattice layers shown in Fig. 2a, *ν* is the Poisson’s ratio of the network, *E* is the 3D Young’s modulus of the network, and *d* = 5 *µ*m is the assumed depth for the channel (i.e. perpendicular to the plane in Figs. 2a). Elastic properties of the 2D triangular network modeled here are known to be *ν* = 1/3 and 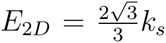^68,69^. We use the subscript ‘2D’ to distinguish *E*_2_*_D_* from the 3D Young’s modulus denoted by *E*. For equal force and deformations, these moduli are interconnected by *E* = *E*_2_*_D_/d*.

**SI Figure 1:**
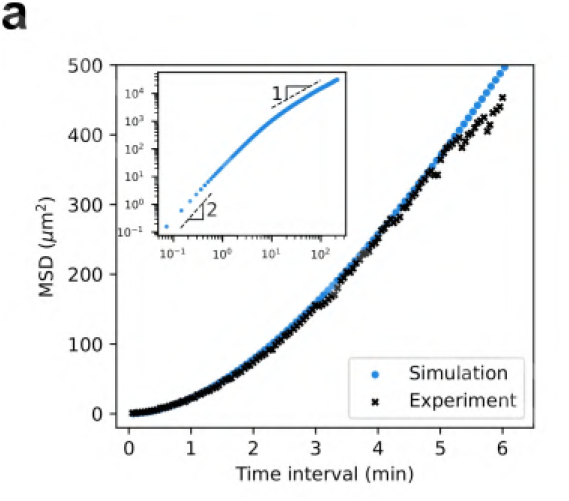
Migration and timescale calibration of the CPM model. **a.** Experimental data^34^ were used to calibrate the model’s MSD. The inset shows the same data in log scale. A scaling of MSD(*τ*) ∝ *τ*^2^ is observed for short time lags, corresponding to ballistic motion, which changes into MSD(*τ*) ∝ *τ* for larger time-lags corresponding to random walk behavior.

**SI Figure 2:**
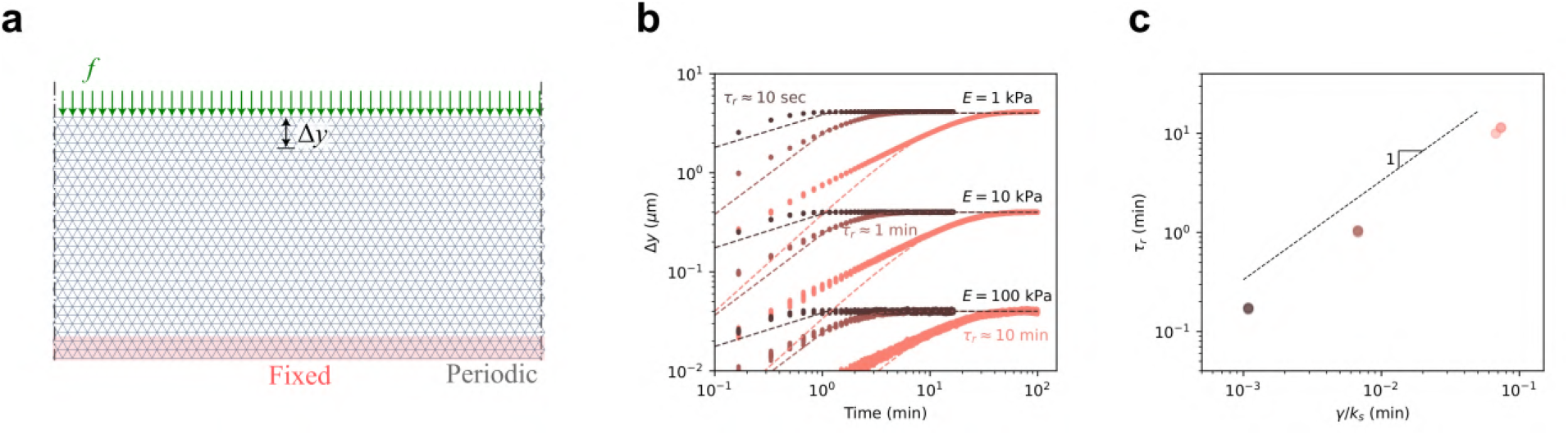
Viscoelastic characterization of the microchannel networks. **a.** Schematic of the simulated creep test. **b.** Simulation results for the vertical displacement for various elastic properties. Dashed lines show least squares fit of the elastic deformation Δ*y* to Eqn. 11 using Eqn. 12. **c.** Relationship between relaxation time and the input drag and bond stiffness.

Unlike the elastic properties, the analytical relationship that connects relaxation time to the drag coefficient is more complex. Therefore, least squared fitting was used to link the relaxation time, *τ_r_* to the input values of the drag coefficient *γ*. In this fitting, Δ*y*(*t*) data was fitted to Eqn. 11 using Eqn. 12, where only the relaxation time *τ_r_* was used as a fitting parameter. The fitted results are shown as dashed lines in SI Fig. 2b. Noting that the data in SI Fig. 2b are shown in logarithmic scale, there seems to be a shorter timescale in the model that the Kelvin-Voigt model does not represent. We speculate that this timescale might be related to propagation of the force in the network. A linear relationship with exponent of 1 results between the (output) relaxation time and (input) timescale in the model defined 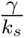 (SI Fig. 2). The linear relationship between these two timescales suggests that drag dominates the viscous response of the network. To summarize, in this section we established a connection between the input properties, *γ*, *k_s_*, and *l*_0_ and the output viscoelastic properties, *E*, *ν*, and *τ_r_* for the triangular networks used in the current study.

## References

(1) Paluch, E. K.; Aspalter, I. M.; Sixt, M. Focal adhesion–independent cell migration. Annual review of cell and developmental biology 2016, 32, 469–490.

(2) Van Helvert, S.; Storm, C.; Friedl, P. Mechanoreciprocity in cell migration. Nature cell biology 2018, 20, 8–20.

(3) Bodor, D. L.; Pönisch, W.; Endres, R. G.; Paluch, E. K. Of cell shapes and motion: the physical basis of animal cell migration. Developmental cell 2020, 52, 550–562.

(4) Lämmermann, T.; Sixt, M. Mechanical modes of ‘amoeboid’cell migration. Current opinion in cell biology 2009, 21, 636–644.

(5) Yamada, K. M.; Sixt, M. Mechanisms of 3D cell migration. Nature Reviews Molecular Cell Biology 2019, 20, 738–752.

(6) Doyle, A. D.; Sykora, D. J.; Pacheco, G. G.; Kutys, M. L.; Yamada, K. M. 3D mesenchymal cell migration is driven by anterior cellular contraction that generates an extracellular matrix prestrain. Developmental cell 2021, 56, 826–841.

(7) Gaertner, F.; Reis-Rodrigues, P.; De Vries, I.; Hons, M.; Aguilera, J.; Riedl, M.; Leithner, A.; Tasciyan, S.; Kopf, A.; Merrin, J.; others WASp triggers mechanosensitive actin patches to facilitate immune cell migration in dense tissues. Developmental cell 2022, 57, 47–62.

(8) Böhringer, D.; Cóndor, M.; Bischof, L.; Czerwinski, T.; Gampl, N.; Ngo, P. A.; Bauer, A.; Voskens, C.; López-Posadas, R.; Franze, K.; others Dynamic traction force measurements of migrating immune cells in 3D biopolymer matrices. Nature Physics 2024, 20, 1816–1823.

(9) Buttenschön, A.; Edelstein-Keshet, L. Bridging from single to collective cell migration: A review of models and links to experiments. PLoS computational biology 2020, 16, e1008411.

(10) Crossley, R. M.; Johnson, S.; Tsingos, E.; Bell, Z.; Berardi, M.; Botticelli, M.; Braat, Q. J.; Metzcar, J.; Ruscone, M.; Yin, Y.; others Modeling the extracellular matrix in cell migration and morphogenesis: a guide for the curious biologist. Frontiers in cell and developmental biology 2024, 12, 1354132.

(11) Quinones, W.; Huse, J.; Goodin, D. A.; Lung, Z.; Teer, L.; Frieboes, H. B.; Chen, J. Confined cell migration: Insights from in vitro and in silico methodologies. Biophysics reviews 2026, 7.

(12) Tsingos, E.; Bakker, B. H.; Keijzer, K. A. E.; Hupkes, H. J.; Merks, R. M. H. Hybrid cellular Potts and bead-spring modeling of cells in fibrous extracellular matrix. Biophysical Journal 2023, 122, 2609–2622.

(13) Hirashima, T.; Rens, E. G.; Merks, R. M. H. Cellular Potts modeling of complex multicellular behaviors in tissue morphogenesis. Development, Growth & Differentiation 2017, 59, 329–339, _eprint: https://onlinelibrary.wiley.com/doi/pdf/10.1111/dgd.12358.

(14) Graner, F.; Glazier, J. A. Simulation of biological cell sorting using a two-dimensional extended Potts model. Physical review letters 1992, 69, 2013.

(15) Wortel, I. M. N.; Niculescu, I.; Kolijn, P. M.; Gov, N. S.; Boer, R. J. d.; Textor, J. Local actin dynamics couple speed and persistence in a cellular Potts model of cell migration. Biophysical Journal 2021, 120, 2609–2622.

(16) Braat, Q. J.; Beslmüller, K.; Storm, C.; Danen, E. H.; Janssen, L. M. Adhesion-driven invasion: disentangling the interplay between cell-cell and cell-matrix interactions in cancer cell migration. Biophysical Journal 2026, 125, 1597–1613.

(17) Krause, M.; Yang, F. W.; Te Lindert, M.; Isermann, P.; Schepens, J.; Maas, R. J.; Venkataraman, C.; Lammerding, J.; Madzvamuse, A.; Hendriks, W.; others Cell migration through three-dimensional confining pores: speed accelerations by deformation and recoil of the nucleus. Philosophical Transactions of the Royal Society B: Biological Sciences 2019, 374, 20180225.

(18) Broedersz, C. P.; MacKintosh, F. C. Modeling semiflexible polymer networks. Reviews of Modern Physics 2014, 86, 995–1036.

(19) Riedel, S.; Hietschold, P.; Krömmelbein, C.; Kunschmann, T.; Konieczny, R.; Knolle, W.; Mierke, C. T.; Zink, M.; Mayr, S. G. Design of biomimetic collagen matrices by reagent-free electron beam induced crosslinking: Structure-property relationships and cellular response. Materials & Design 2019, 168, 107606.

(20) van der Net, A.; Rahman, Z.; Bordoloi, A. D.; Muntz, I.; Ten Dijke, P.; Boukany, P. E.; Koenderink, G. H. EMT-related cell-matrix interactions are linked to states of cell unjamming in cancer spheroid invasion. Iscience 2024, 27.

(21) Keijzer, K. A. E.; Tsingos, E.; Merks, R. M. H. How cells align to structured collagen fibrils: a hybrid cellular Potts and molecular dynamics model with dynamic mechanosensitive focal adhesions. Frontiers in Cell and Developmental Biology 2025, 12.

(22) Abugattas-Núñez Del Prado, J.; Keijzer, K. A.; Tsingos, E.; Merks, R. M. Laminin and Fibronectin Cooperate to Guide Endothelial Self-Organization During Intersegmental Vessel Formation. bioRxiv 2026, 2026–03.

(23) Glazier, J. A.; Balter, A. In Single-Cell-Based Models in Biology and Medicine; Anderson, A. R. A., Chaplain, M. A. J., Rejniak, K. A., Eds.; Birkhäuser: Basel, 2007; pp 79–106.

(24) Magno, R.; Grieneisen, V. A.; Marée, A. F. The biophysical nature of cells: potential cell behaviours revealed by analytical and computational studies of cell surface mechanics. BMC Biophysics 2015, 8, 1–37, Number: 1.

(25) Savill, N. J.; Hogeweg, P. Modelling morphogenesis: from single cells to crawling slugs. Journal of theoretical biology 1997, 184, 229–235.

(26) Niculescu, I.; Textor, J.; Boer, R. J. d. Crawling and Gliding: A Computational Model for Shape-Driven Cell Migration. PLOS Computational Biology 2015, 11, e1004280.

(27) Merks, R. M. H.; Brodsky, S. V.; Goligorksy, M. S.; Newman, S. A.; Glazier, J. A. Cell elongation is key to in silico replication of in vitro vasculogenesis and subsequent remodeling. Developmental Biology 2006, 289, 44–54.

(28) Anderson, J. A.; Lorenz, C. D.; Travesset, A. General purpose molecular dynamics simulations fully implemented on graphics processing units. Journal of Computational Physics 2008, 227, 5342–5359.

(29) Veen, L. E.; Hoekstra, A. G. Easing multiscale model design and coupling with MUSCLE 3. International Conference on Computational Science. 2020; pp 425–438.

(30) Chan, C. E.; Odde, D. J. Traction dynamics of filopodia on compliant substrates. Science 2008, 322, 1687–1691.

(31) Bornschlögl, T. How filopodia pull: what we know about the mechanics and dynamics of filopodia. Cytoskeleton 2013, 70, 590–603.

(32) García-Arcos, J. M.; Jha, A.; Waterman, C. M.; Piel, M. Blebology: principles of bleb-based migration. Trends in Cell Biology 2024, 34, 838–853.

(33) Perlin, K. Improving noise. Proceedings of the 29th annual conference on Computer graphics and interactive techniques. 2002; pp 681–682.

(34) Liu, X.; Welf, E. S.; Haugh, J. M. Linking morphodynamics and directional persistence of T lymphocyte migration. Journal of The Royal Society Interface 2015, 12, 20141412.

(35) Miroshnikova, Y. A.; Jorgens, D. M.; Spirio, L.; Auer, M.; Sarang-Sieminski, A. L.; Weaver, V. M. Engineering strategies to recapitulate epithelial morphogenesis within synthetic three-dimensional extracellular matrix with tunable mechanical properties*. Physical Biology 2011, 8, 026013.

(36) Joshi, J.; Mahajan, G.; Kothapalli, C. R. Three-dimensional collagenous niche and azacytidine selectively promote time-dependent cardiomyogenesis from human bone marrow-derived MSC spheroids. Biotechnology and Bioengineering 2018, 115, 2013–2026, _eprint: https://analyticalsciencejournals.onlinelibrary.wiley.com/doi/pdf/10.1002/bit.26714.

(37) Alcaraz, J.; Mori, H.; Ghajar, C. M.; Brownfield, D.; Galgoczy, R.; Bissell, M. J. Collective epithelial cell invasion overcomes mechanical barriers of collagenous extracellular matrix by a narrow tube-like geometry and MMP14-dependent local softening. Integrative Biology 2011, 3, 1153–1166.

(38) Xu, B.; Li, H.; Zhang, Y. Understanding the viscoelastic behavior of collagen matrices through relaxation time distribution spectrum. Biomatter 2013, 3, e24651.

(39) Knapp, D. M.; Barocas, V. H.; Moon, A. G.; Yoo, K.; Petzold, L. R.; Tranquillo, R. T. Rheology of reconstituted type I collagen gel in confined compression. Journal of Rheology 1997, 41, 971–993.

(40) Dillard, P.; Varma, R.; Sengupta, K.; Limozin, L. Ligand-Mediated Friction Determines Morphodynamics of Spreading T Cells. Biophysical Journal 2014, 107, 2629–2638.

(41) Teague, T. K.; Munn, L.; Zygourakis, K.; McIntyre, B. W. Analysis of lymphocyte activation and proliferation by video microscopy and digital imaging. Cytometry 1993, 14, 772–782, _eprint: https://onlinelibrary.wiley.com/doi/pdf/10.1002/cyto.990140710.

(42) Prass, M.; Jacobson, K.; Mogilner, A.; Radmacher, M. Direct measurement of the lamellipodial protrusive force in a migrating cell. The Journal of cell biology 2006, 174, 767–772.

(43) Paul, C. D.; Hung, W.-C.; Wirtz, D.; Konstantopoulos, K. Engineered models of confined cell migration. Annual review of biomedical engineering 2016, 18, 159–180.

(44) Rens, E. G.; Edelstein-Keshet, L. From energy to cellular forces in the Cellular Potts Model: An algorithmic approach. PLoS computational biology 2019, 15, e1007459.

(45) Mehling, M.; Frank, T.; Albayrak, C.; Tay, S. Real-time tracking, retrieval and gene expression analysis of migrating human T cells. Lab on a Chip 2015, 15, 1276–1283.

(46) Lin, F.; Butcher, E. C. T cell chemotaxis in a simple microfluidic device. Lab on a Chip 2006, 6, 1462–1469.

(47) Tan, J. L.; Tien, J.; Pirone, D. M.; Gray, D. S.; Bhadriraju, K.; Chen, C. S. Cells lying on a bed of microneedles: an approach to isolate mechanical force. Proceedings of the National Academy of Sciences 2003, 100, 1484–1489.

(48) Balaban, N. Q.; Schwarz, U. S.; Riveline, D.; Goichberg, P.; Tzur, G.; Sabanay, I.; Mahalu, D.; Safran, S.; Bershadsky, A.; Addadi, L.; others Force and focal adhesion assembly: a close relationship studied using elastic micropatterned substrates. Nature cell biology 2001, 3, 466–472.

(49) Allan, C.; Chaudhuri, O. Regulation of cell migration by extracellular matrix mechanics at a glance. Journal of Cell Science 2025, 138, jcs263574.

(50) Irimia, D.; Toner, M. Spontaneous migration of cancer cells under conditions of mechanical confinement. Integrative Biology 2009, 1, 506–512.

(51) Kraning-Rush, C. M.; Carey, S. P.; Lampi, M. C.; Reinhart-King, C. A. Microfabricated collagen tracks facilitate single cell metastatic invasion in 3D. Integrative Biology 2013, 5, 606–616.

(52) Doyle, A. D.; Wang, F. W.; Matsumoto, K.; Yamada, K. M. One-dimensional topography underlies three-dimensional fibrillar cell migration. Journal of cell biology 2009, 184, 481–490.

(53) Beunk, L.; Bakker, G.-J.; van Ens, D.; Bugter, J.; Gal, F.; Svoren, M.; Friedl, P.; Wolf, K. Actomyosin contractility requirements and reciprocal cell–tissue mechanics for cancer cell invasion through collagen-based channels. The European Physical Journal E 2022, 45, 48.

(54) Brückner, D. B.; Fink, A.; Schreiber, C.; Röttgermann, P. J.; Rädler, J. O.; Broedersz, C. P. Stochastic nonlinear dynamics of confined cell migration in two-state systems. Nature Physics 2019, 15, 595–601.

(55) Brückner, D. B.; Schmitt, M.; Fink, A.; Ladurner, G.; Flommersfeld, J.; Arlt, N.; Hannezo, E.; Rädler, J. O.; Broedersz, C. P. Geometry adaptation of protrusion and polarity dynamics in confined cell migration. Physical Review X 2022, 12, 031041.

(56) Renkawitz, J.; Kopf, A.; Stopp, J.; De Vries, I.; Driscoll, M. K.; Merrin, J.; Hauschild, R.; Welf, E. S.; Danuser, G.; Fiolka, R.; others Nuclear positioning facilitates amoeboid migration along the path of least resistance. Nature 2019, 568, 546–550.

(57) Salmon, H.; Franciszkiewicz, K.; Damotte, D.; Dieu-Nosjean, M.-C.; Validire, P.; Trautmann, A.; Mami-Chouaib, F.; Donnadieu, E.; others Matrix architecture defines the preferential localization and migration of T cells into the stroma of human lung tumors. The Journal of clinical investigation 2012, 122, 899–910.

(58) Nicolas-Boluda, A.; Vaquero, J.; Vimeux, L.; Guilbert, T.; Barrin, S.; KantariMimoun, C.; Ponzo, M.; Renault, G.; Deptula, P.; Pogoda, K.; others Tumor stiffening reversion through collagen crosslinking inhibition improves T cell migration and anti-PD-1 treatment. elife 2021, 10, e58688.

(59) Wolf, K.; Te Lindert, M.; Krause, M.; Alexander, S.; Te Riet, J.; Willis, A. L.; Hoffman, R. M.; Figdor, C. G.; Weiss, S. J.; Friedl, P. Physical limits of cell migration: control by ECM space and nuclear deformation and tuning by proteolysis and traction force. Journal of Cell Biology 2013, 201, 1069–1084.

(60) Castro-Castro, A.; Marchesin, V.; Monteiro, P.; Lodillinsky, C.; Rossé, C.; Chavrier, P. Cellular and molecular mechanisms of MT1-MMP-dependent cancer cell invasion. Annual review of cell and developmental biology 2016, 32, 555–576.

(61) Gaggioli, C.; Hooper, S.; Hidalgo-Carcedo, C.; Grosse, R.; Marshall, J. F.; Harrington, K.; Sahai, E. Fibroblast-led collective invasion of carcinoma cells with differing roles for RhoGTPases in leading and following cells. Nature cell biology 2007, 9, 1392–1400.

(62) Burger, G. A.; van de Water, B.; Le Dévédec, S. E.; Beltman, J. B. Density-Dependent Migration Characteristics of Cancer Cells Driven by Pseudopod Interaction. Frontiers in Cell and Developmental Biology 2022, 10.

(63) Van Steijn, L.; Wondergem, J. A.; Schakenraad, K.; Heinrich, D.; Merks, R. M. Deformability and collision-induced reorientation enhance cell topotaxis in dense microenvironments. Biophysical Journal 2023, 122, 2791–2807.

(64) Rens, E. G.; Merks, R. M. Cell shape and durotaxis explained from cell-extracellular matrix forces and focal adhesion dynamics. iScience 2020, 23.

(65) Steijn, L. v.; Wortel, I. M. N.; Sire, C.; Dupré, L.; Theraulaz, G.; Merks, R. M. H. Computational modelling of cell motility modes emerging from cell-matrix adhesion dynamics. PLOS Computational Biology 2022, 18, e1009156.

(66) Paul, C. D.; Mistriotis, P.; Konstantopoulos, K. Cancer cell motility: lessons from migration in confined spaces. Nature reviews cancer 2017, 17, 131–140.

(67) Rosen, M. E.; Grant, C. P.; Dallon, J. C. Mean square displacement for a discrete centroid model of cell motion. PLOS ONE 2021, 16, e0261021.

(68) Alzebdeh, K.; Ostoja-Starzewaski, M. On a Spring-Network Model and Effective Elastic Moduli of Granular Materials. Journal of Applied Mechanics 1999, 66, 172–180.

(69) Nikolić, M.; Karavelić, E.; Ibrahimbegovic, A.; Miščević, P. Lattice Element Models and Their Peculiarities. Archives of Computational Methods in Engineering 2018, 25, 753–784.

